# Environmental DNA and camera traps capture different ecological signals of beaver and otter spatial and temporal activity

**DOI:** 10.64898/2026.11.30.769485

**Authors:** Clare Cowgill, James D. J. Gilbert, Ian Convery, Cath Bashforth, Rachel Midgely, Lori Lawson Handley

## Abstract

Conservation management requires monitoring tools that can capture the spatial and temporal dynamics of species habitat use. Effective biodiversity monitoring therefore benefits from approaches that detect different facets of species ecology. We combined year-round environmental DNA (eDNA) metabarcoding with continuous camera trapping inside a 10-ha beaver enclosure to test how behaviour and environmental conditions shape detectability of all vertebrates. Across 130 eDNA samples and >9,000 camera detections, the two methods recorded overlapping but distinct vertebrate communities. Sixty-one vertebrate taxa were detected with eDNA, 39 with cameras, and 32 taxa shared between methods. We then focused on Eurasian beavers (*Castor fiber*) and Eurasian otters (*Lutra lutra*), two semi-aquatic mammals that share habitat but differ markedly in their behaviour to investigate which environmental and behavioural factors influence eDNA detection. Beaver eDNA detections were consistently high and were strongly predicted by recent upstream activity and proximity to their lodge, indicating sustained DNA release in flowing water. Otter eDNA detections were less frequent than camera detections but showed a clear seasonal trend that echoed camera-based activity, with most variation captured at the monthly scale rather than by site-level activity, consistent with intermittent water contact and low shedding rates. Beaver detections were positively associated with recent activity, whereas otter detections were associated with lower volumes of water filtered. No other behavioural or environmental variables significantly predicted eDNA detection for either species. Camera traps revealed pronounced spatial differences in site use for both species, whereas eDNA showed largely uniform spatial patterns. Together, these findings show that eDNA and camera traps capture distinct ecological signals rather than simply redundant detections. For semi-aquatic mammals, eDNA primarily reflects patterns of water use and transport, whereas camera traps resolve fine-scale spatial behaviour and site use.

## Introduction

Effective biodiversity monitoring underpins global conservation efforts, providing evidence for assessing species status, responses to environmental stressors, and guiding management strategies. Global biodiversity loss has been widely documented (Butchart et al., 2010), making reliable monitoring frameworks essential (Pimm et al., 2015; Stephenson, 2020). Meeting the targets set in international (e.g. Kunming-Montreal Global Biodiversity Framework Targets 1, 2, 4 & 8; (Convention on Biological Diversity, 2022)) and national frameworks (e.g. UK Biodiversity Indicators, DEFRA, 2024) requires reliable data on species presence, abundance, and ecological function. Monitoring must also resolve spatial and temporal dynamics of occupancy and activity, particularly in reintroduction and rewilding contexts, to understand how species use habitats and influence the ecological community (Pettorelli et al., 2018). Single-method surveys often provide incomplete perspectives due to detection biases, highlighting the need for integrated approaches capable of capturing different dimensions of species ecology (Sparrow et al., 2020; Cowgill et al., 2025).

Camera traps provide direct visual records of animal activity, behaviour, and spatio-temporal patterns. Detection efficiency varies with species traits and habitat structure, meaning small-bodied, nocturnal, or semi-aquatic taxa are often under-represented (Burton et al., 2015; Caravaggi et al., 2020). Environmental DNA (eDNA) metabarcoding offers a complementary approach, detecting organisms through genetic material shed into the environment and collected from substrates such as water, soil and air (see (Didaskalou et al., 2022) for an introductory review). This non-invasive method can reveal species that are rarely observed (Deiner et al., 2017), including semi-aquatic and terrestrial mammals, complementing camera-based approaches (Harper et al., 2019). Comparisons of eDNA and cameras find they detect overlapping yet distinct subsets of species (Lyet et al., 2021; Cowgill et al., 2026). Integrating these methods is therefore essential for comprehensive biodiversity assessment (Sales et al., 2020; Stephenson, 2020; Cowgill et al., 2025).

However, key gaps remain in understanding how animal behaviour translates into molecular signals, particularly for terrestrial and semi-aquatic species. eDNA detection is influenced by species shedding rates, DNA transport, and rate of DNA degradation (Rodgers & Mock, 2015; Mas-Carrió et al., 2022), but the extent to which behavioural factors, such as water contact, activity patterns, and ecological traits, govern detection under field conditions remains relatively unresolved (Harper et al., 2019; Goralczyk et al., 2025). Behaviour is expected to shape eDNA shedding rates, timing, and spatial distribution, with prolonged water-contact and defecation producing substantially stronger eDNA signals than brief interactions (Sauseng & Schenekar, 2025). Mammals with intermittent water contact produce sparser, short-lived signals relative to aquatic taxa, emphasising the importance of interactions with water in shaping detectability (Harper et al., 2019). Understanding whether eDNA reflects contemporary local presence or instead accumulated or transported material, and how this aligns with camera-derived activity, is key to interpreting eDNA detection patterns.

Freshwater systems collect information on terrestrial and semi-aquatic species, with rivers and streams acting as “conveyor belts” that integrate signals across catchments (Deiner et al., 2016). Environmental factors such as water temperature (Lamb et al., 2022), UV exposure (Strickler et al., 2015), rainfall (Xu & Nukazawa, 2025) and pH (Seymour et al., 2018) can influence eDNA degradation, transport and detectability in aquatic environments. Interpreting eDNA data from flowing water presents additional challenges due to variable flow dynamics influencing advection, dilution, and resuspension of DNA, which can decouple eDNA signals from local, contemporary presence, generating patchy distributions (Deiner et al., 2016; Stoeckle et al., 2017; Carraro et al., 2020; Curtis et al., 2021). An outstanding question is how these environmental processes interact with species’ activity and behaviour to shape detectable eDNA signals, and which processes most strongly influence detection. This is particularly challenging for terrestrial and semi-aquatic mammals with intermittent water contact (Harper et al., 2019; Goralczyk et al., 2025).

The Eurasian beaver (*Castor fiber*) and Eurasian otter (*Lutra lutra*) are sympatric semi-aquatic mammals of conservation importance (Brugger et al., 2020; Rosell et al., 2025), but with very different ecologies and behaviours. In addition to being archetypal ecosystem engineers, beavers are opportunistic generalist herbivores that maintain near-continuous water contact through aquatic foraging and dam building (Rosell et al., 2005; Law et al., 2017; Brazier et al., 2021). They can be detected in aquatic eDNA samples over distances of 2-5 km depending on season (Macarthur et al., 2026), aligning with upstream activity (Burgher et al., 2024). Otters are predators of freshwater systems that engage with water intermittently for hunting and travel (Mason & Macdonald, 1987; Reid et al., 1994). In contrast to beavers, they are considered to leave weak, patchy eDNA signals and are frequently missed by metabarcoding, often requiring intensive sampling or targeted qPCR for reliable detection, which might be in part due to low population densities (Harper et al., 2019; Broadhurst et al., 2021; Jamwal et al., 2023). Otters are known to be attracted to beaver-modified environments, likely due to the increased habitat heterogeneity and prey availability provided by beaver habitat modification (LeBlanc et al., 2007; Nummi et al., 2019). The contrasting behaviours but shared habitat use of beavers and otters therefore provide an opportunity to test how species-specific activity patterns interact with environmental factors to influence detectability with molecular and camera-based methods.

We combine a year-long eDNA metabarcoding and camera trap survey within an enclosed beaver reintroduction site to examine how behaviour, environmental factors (e.g. flow, water temperature, pH), and spatial and temporal variation shape local-scale species detectability. We asked:

1. How do eDNA and camera traps differ in detecting vertebrate diversity and focal species (beavers and otters) across space and time?
2. Which environmental and behavioural factors influence eDNA detection for beavers and otters?
3. How can eDNA and camera data best be integrated to provide a more complete understanding of species ecology?

We hypothesised that (i) eDNA and camera traps detect complementary subsets of vertebrate communities; (ii) beavers exhibit more consistent eDNA signals from their continuous water contact and stable site use, while otter detection is more variable across space and time due to intermittent site use; and (iii) for both species, eDNA detection will be influenced by species activity and environmental conditions, though the strength and direction of these relationships may differ between species. By jointly analysing molecular and behavioural datasets, we evaluate the processes driving eDNA detection and give recommendations for integrating camera trap and eDNA data.

## Methods

### Study Site

The Cropton Forest beaver reintroduction project (North Yorkshire, UK) is a fenced 10 ha enclosure containing over 800 m of stream (Fig. 1), established as part of a natural flood-management initiative following severe downstream flooding in 2007 (Beaver Trust, 2023). A pair of beavers were introduced in April 2019, and has since expanded to a family of ten. Otter activity has more than doubled across the site since this introduction (Smith et al., 2026), with at least four individuals using the enclosure during our study period. The site comprises lentic ponds, slow-flowing channels and artificial leaky dams within coniferous plantation. The enclosure provides a controlled context where species presence is known and activity can be quantified, though this limits generalisation to open systems, which likely have lower population densities and less predictable space use.

**Fig 1.**
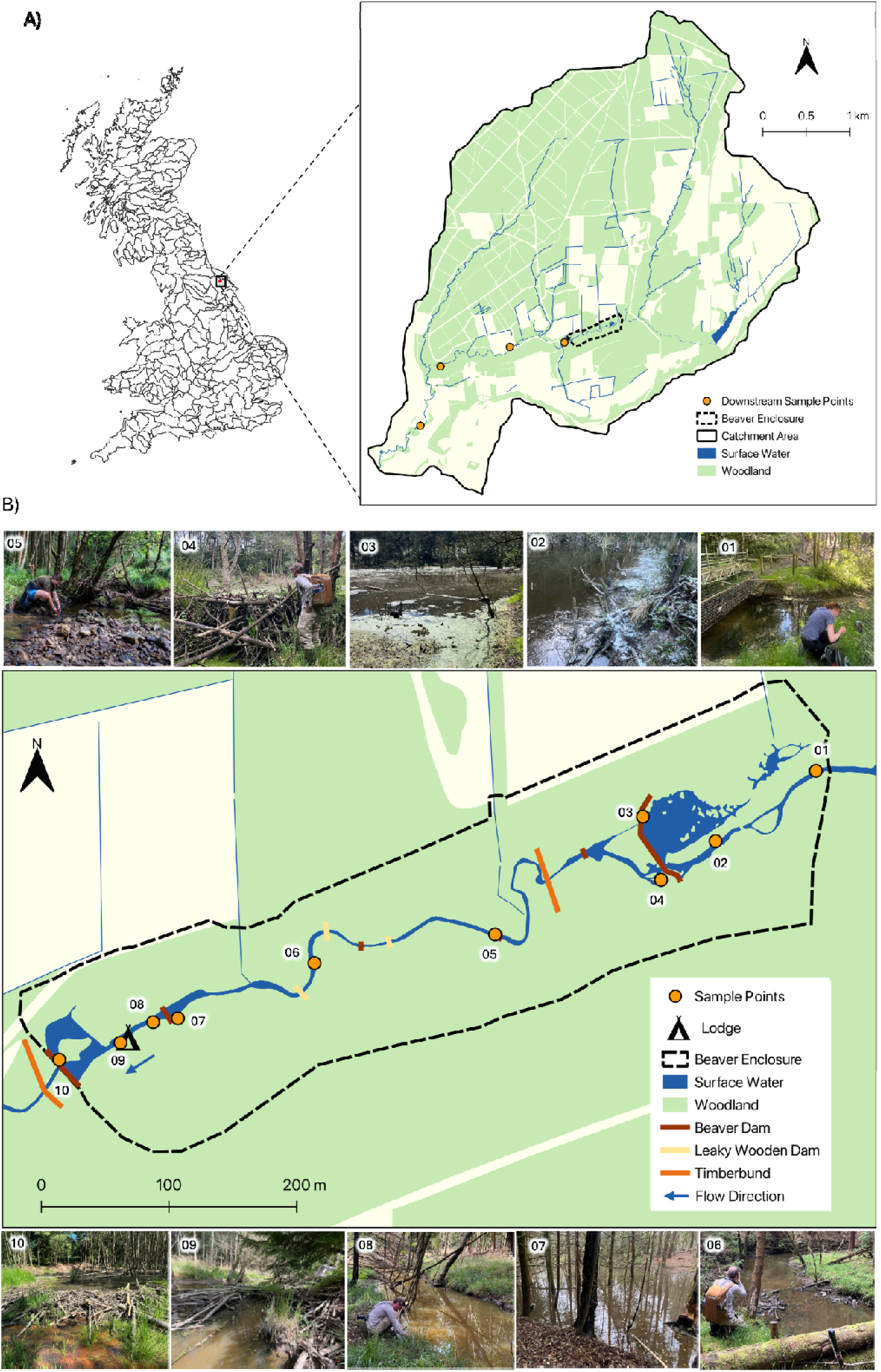
**A)** UK catchment boundaries shown at HydroBASINS Level 8 resolution (∼sub-catchments of several hundred to a few thousand km²) with the catchment area for the river containing the beaver enclosure and downstream sampling locations. **B)** Beaver enclosure sampling locations (labelled 1 inflow, to 10 outflow), and key hydrological features. Photos by CC, LLH and Matthew Morgan.

### eDNA sampling

Ten 2 L water eDNA samples were collected monthly between September 2023 and September 2024 from 10 fixed locations along the stream within the beaver enclosure (N = 130). Sampling locations encompassed a range of hydrological and beaver impoundments including the lodge, up and downstream of dams and the inflow (Fig. 1). A further four samples were collected quarterly from fixed points up to 3.5 km downstream to assess eDNA transport (N = 16; Fig. 1). Sampling followed strict contamination control protocols including the use of sterile gloves and bleach-sterilised 2 L sampling bottles (soaked in 10% bleach for 20 minutes, 5% Lipsol detergent for 5 minutes, rinsed with purified water) and a field blank for each month (purified water in a sampling bottle, stored with the environmental samples in the field). Water flow (stream flowmeter, 0.05 m/s accuracy; Geopacks, UK), temperature and pH (Hanna Instruments, UK) were recorded alongside each sample.

Samples were filtered within 24 h of collection using manifold units through two 0.45 μm cellulose ester membrane filters (47 mm; Whatman, UK) per sample, each run for 20 min, with total volume recorded. Filters were stored in 5 ml sterile tubes (Axygen, Fisher Scientific, UK) containing garnet beads (1 g each of 0.15 mm and 1–1.4 mm) at −20 °C.

### eDNA laboratory methods

The laboratory and bioinformatics workflow was based on the <u>protocols.io</u> workflow. DNA was extracted from water samples using the Mu-DNA water protocol (Sellers et al., 2018), a flexible modular lysis and silica-binding method. Both filters from each sample were combined during extraction to maximise DNA yield. Extraction blanks containing only the extraction reagents were included in every batch of extractions. Extracts were stored at −20°C.

We used nested two-step metabarcoding with dual MID-taggin (Griffiths et al., 2023), targeting the vertebrate 12S region using primers 12S-V5-F (5′-ACTGGGATTAGATACCCC-3′) and 12S-V5-R (5′-TAGAACAGGCTCCTCTAG-3′) (Riaz et al., 2011; Kelly et al., 2014). Primers were chosen for their ability to amplify a wide range of vertebrate taxa including mammals, birds and amphibians. First-round PCRs (25 μl; Q5 High-Fidelity polymerase, New England Biolabs) were run in triplicate and pooled. Each sub-library (up to 24 samples) included a PCR negative and a positive control (African cichlid *Astatotilapia calliptera*, 0.05 ng/μl). Cycling was 98°C for 5 min; 35 cycles of 98°C for 10 s, 58°C for 20 s and 72°C for 30 s; and 72°C for 7 min. Samples were pooled within sub-libraries by band intensity on a 2% agarose gel, and those showing potential inhibition (poor amplification and/or no primer-dimer) were diluted 1:10 and re-amplified. Amplicons underwent double-size magnetic bead purification (Mag-BIND RznPure Plus beads, 0.9x ratio with supernatant retained, then 0.15x ratio with supernatant discarded). A second PCR (50 μl reaction) added Illumina adapters and indices (cycling: 95°C for 3 min; 10 cycles of 98°C for 20 s and 72°C for 1 min; 72°C for 5 min), followed by a second double-size cleanup (0.7x ratio retaining the supernatant, 0.15x discarding it). Libraries were quantified (Qubit dsDNA HS; NEBNext Library Quant Kit), pooled equimolarly, diluted to 4 nM and sequenced on an Illumina MiSeq (2 × 300 bp, v3) with 10% PhiX.

### Bioinformatic processing

Sequence data were processed using the Tapirs pipeline (https://github.com/EvoHull/Tapirs). Quality filtering (Q30), trimming, and read merging used fastp (Chen, 2023); clustering and chimera removal used VSEARCH (Rognes et al., 2016), discarding singletons (<3 reads).

Taxonomic assignment used a curated UK vertebrate 12S reference database (Cowgill et al., 2026), applying ≥98% identity and ≥90% coverage thresholds with majority consensus among top BLAST hits. Species-specific limits of detection (LOD) were calculated (Klymus et al., 2020) as the mean reads for a species across all negative controls plus three standard deviations; only detections exceeding this were retained. Following this, detections making up less than <0.05% of a sample’s reads were then removed to exclude likely spurious or low-level contamination signals (taxa removed in Table S2).

Reads assigned to *Homo sapiens* and domestic species (*Bos taurus, Ovis aries, Capra hircus, Sus scrofa, Equus caballus, Canis lupus*) were removed prior to community composition and richness analyses.

### Camera monitoring

Ten motion-activated camera traps (Browning BTC-8E-H4) were deployed at the same ten locations as eDNA sampling. Five were pre-existing cameras used for beaver welfare monitoring by Forestry England, and five were installed on 29 September 2023; all operated until 2 September 2024. Cameras were mounted 30-50 cm above ground or water level, facing the water, and recorded 20 s videos with a 5 s interval between triggers.

All videos were manually annotated using a custom ethogram (Table S2) covering locomotion, feeding, social, territorial/defensive and construction behaviours, developed for beavers, with otter-specific additions. For each detection, we recorded species, number of individuals, age class (adult/juvenile), and whether the behaviour involved direct water contact. From this, we derived visit frequency, group size, and proportional time spent per behavioural category in the 30 days prior to sampling.

### Data analysis

Analyses were conducted in R (v4.5.0; R Core Team, 2025) using tidyverse (Wickham et al., 2019), mgcv (Wood, 2017), brms (Bürkner, 2017), vegan (Oksanen et al., 2025), DHARMa (Hartig, 2024) and ggplot2 (Wickham, 2016). Camera and eDNA data were analysed as presence/absence unless stated. To assess taxonomic overlap, species lists from both methods were aligned to common resolution (species where possible, otherwise genus) and visualised with Venn diagrams. Per-species detection probabilities were the proportion of sampling events (monthly eDNA samples or months of camera footage) in which the taxon was recorded.

#### Spatio-temporal modelling

We modelled beaver and otter detection probability across space and time using binomial generalised additive models (GAMs). Camera detections were aggregated to weekly presence/absence per species × site, balancing temporal resolution against imperfect detection and reducing autocorrelation from repeated use by the same individuals (Goldstein et al., 2024). Daily beaver and otter activity varies with weather, movement patterns and time spent within lodges or holts (Rosell and Campbell-Palmer, 2022), so a daily non-detection does not necessarily indicate absence. eDNA detections were analysed at the individual monthly sample level.

Candidate GAM structures were compared using AIC. For cameras, the best model had species-specific temporal smooths and fixed site effects; for eDNA, complete separation at some species × site combinations meant site was modelled as a penalised random effect (Supporting Methods S1). Temporal predictions were averaged across sites, and site effects expressed as log-relative detection probability. Diagnostics are in Figs S1-2. An exploratory model of proportional read counts is in Fig. S3 and was not used for primary inference.

#### Predictors of eDNA detection

We modelled the probability of detecting beaver and otter eDNA in water samples as a function of species activity, behaviour and environmental covariates. Camera data were summarised for the 30 days before each sample, with detections ≥30 min apart treated as independent visits. Three activity indicators (visit number, mean daily maximum individuals, days since last detection) were highly correlated, so only visits was used.

To account for upstream activity not captured by the focal camera, we derived a weighted activity score (*w*) from the spatio-temporal proximity of upstream detections, since eDNA in flowing water integrates local shedding with upstream transport, declining with distance and time through degradation (Deiner & Altermatt, 2014; Pont et al., 2018). Hydrological transport models use similar weighting (Carraro et al., 2018; Carraro & Altermatt, 2024), but our single linear 1 km stretch was not a network, so we used a simple Cauchy-type kernel instead:

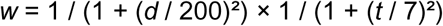

where *d* is upstream distance (m) and *t* is time lag (days). Alternative spatial (200, 500, 1000 m) and temporal (7, 14, 21 days) constants were compared by LOOIC; 200 m and 7 days performed best (Table S3), consistent with short eDNA persistence and limited transport in small streams (Jane et al., 2015; Snyder et al., 2023). Each sample’s score was the sum of weighted detections in the preceding 30 days.

We fitted Bayesian logistic regressions (Bernoulli, logit link) per species with a random intercept for sampling month and weakly informative priors (Supporting Methods S2). Predictors were z-standardised, and collinear predictors (|r| > 0.7 or VIF > 3) were not retained together. A visit-based and a weighted-activity model were compared per species using LOOIC (ΔELPD > 2 indicating improved predictive performance). Additional predictors were retained if they improved fit or had strong ecological justification (water temperature for beaver; flow rate for otter). Because behavioural variables were proportions summing to 1, only one was retained per model. The visit-based model was best supported for otters and the weighted-activity model for beavers:

Otter:

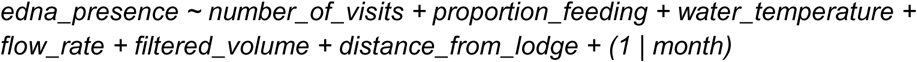

Beaver:

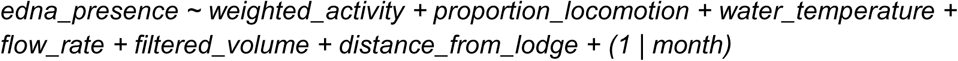

Diagnostics, priors and model comparisons are in Supporting Methods, Figs S4-5 and Table S4.

## Results

Across 130 eDNA samples 9,872,689 reads were generated (mean = 66,432 per sample) with 9,484,178 assigned to taxonomy. Extraction blanks contained *Tinca tinca*, *Pungitius pungitius, Salmo trutta* and *Rana temporaria*; *Phasianus colchicus* was detected in extraction and field blanks, and *Cottus gobio* in field and PCR blanks (LOD read thresholds in Table S5). Cameras recorded 9,828 videos containing vertebrates.

### Community detection comparisons

Sixty-one vertebrate taxa were detected with eDNA (21 mammals, 29 birds, three amphibians, eight fish; Fig. 2A); 39 with cameras (14 mammals, 24 birds, one amphibian); 32 taxa were shared between methods (Fig. 2A). Among mammals and birds, seven taxa were camera-only, 19 were eDNA-only, with 31 taxa shared across methods (Fig. 2B). Several species of conservation concern were detected exclusively with eDNA including Spotted Flycatcher (*Muscicapa striata*) and harvest mouse (*Micromys minutus*). Most method-exclusive detections occurred in only one or two samples or videos, suggesting rare taxa. The exception was the invasive American mink (*Neogale vison*), recorded by cameras eight times across four months but never by eDNA.

**Figure 2:**
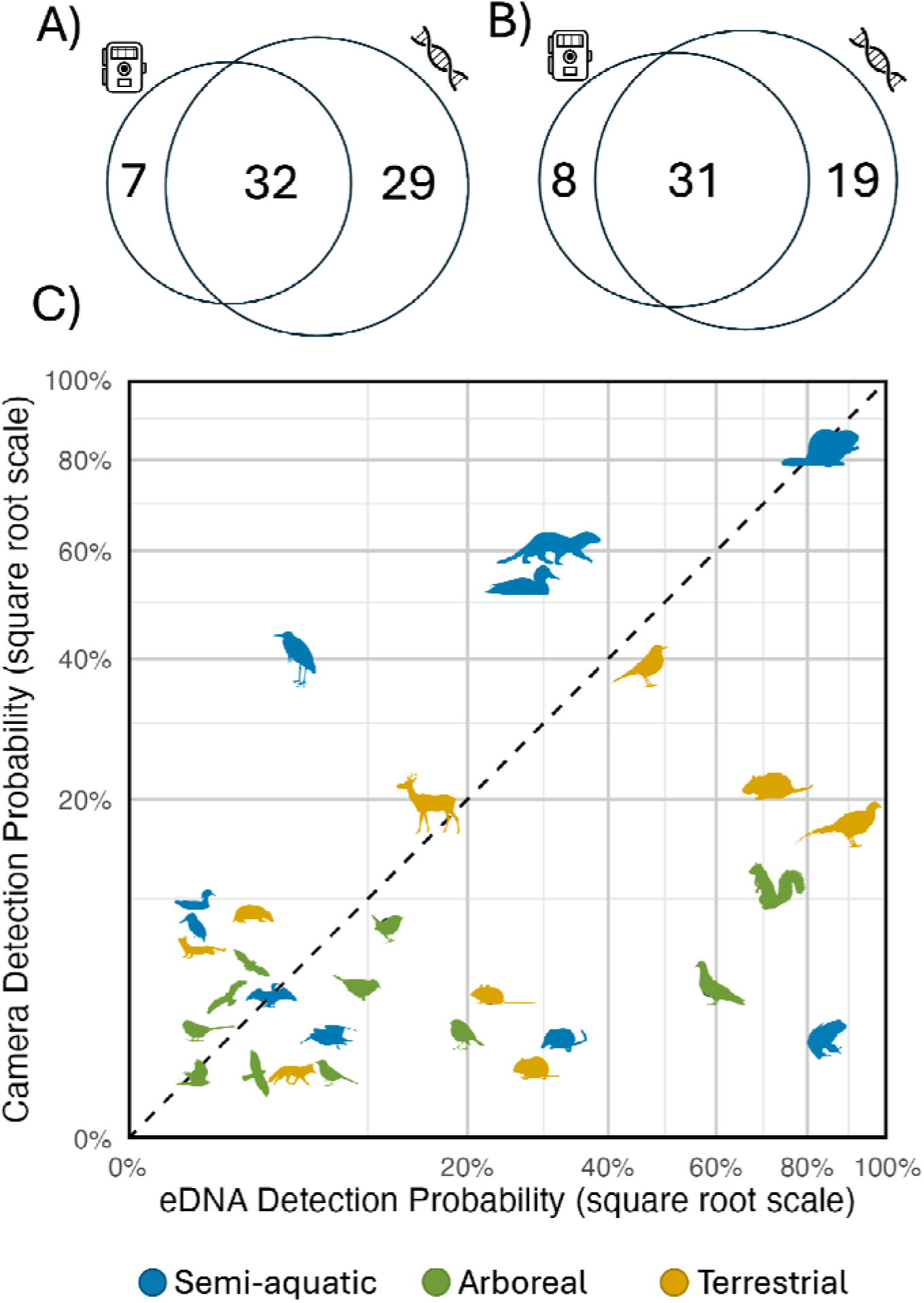
**A)** Venn diagram of vertebrate taxa detected by eDNA and cameras. **B)** As A, for birds and mammals only. **C)** Species-level detection probabilities for taxa detected by both methods (square-root scale); the 1:1 dashed line shows equal detection rate. Colours show primary lifestyle: semi-aquatic (blue), terrestrial (yellow), arboreal (green). Silhouettes from phylopic.org.

Detection rates of shared taxa were positively but non-significantly correlated between methods (Spearman’s ρ = 0.33, p = 0.08; Fig. 2C). Beavers had high detection rates with both methods (eDNA = 85% of samples; cameras = 83% of monthly sampling periods per site). Otters and grey herons (*Ardea cinerea*) were recorded more often by cameras (otter = 61% vs 32% eDNA; heron = 42% vs 5%), whereas pheasant had the highest eDNA detection probability (92%).

### Spatio-temporal detections

Beavers and otters were recorded year-round, but detection probability varied seasonally and between methods. The camera detection model showed clear seasonality for both species (significant temporal smooths: beaver edf = 5.98, χ² = 38.40, p < 0.01; otter edf = 5.22, χ² = 73.27, p < 0.01; Fig. 3A), with beaver peaks in November and June and an otter peak in April. Modelled otter eDNA detection was also seasonal, peaking in February-March (edf = 3.04, χ² = 11.25, p = 0.017; Fig. 3B), whereas beaver eDNA detection was uniformly high throughout the year (edf = 1.24, χ² = 0.24, p = 0.703; Fig. 3B).

**Figure 3:**
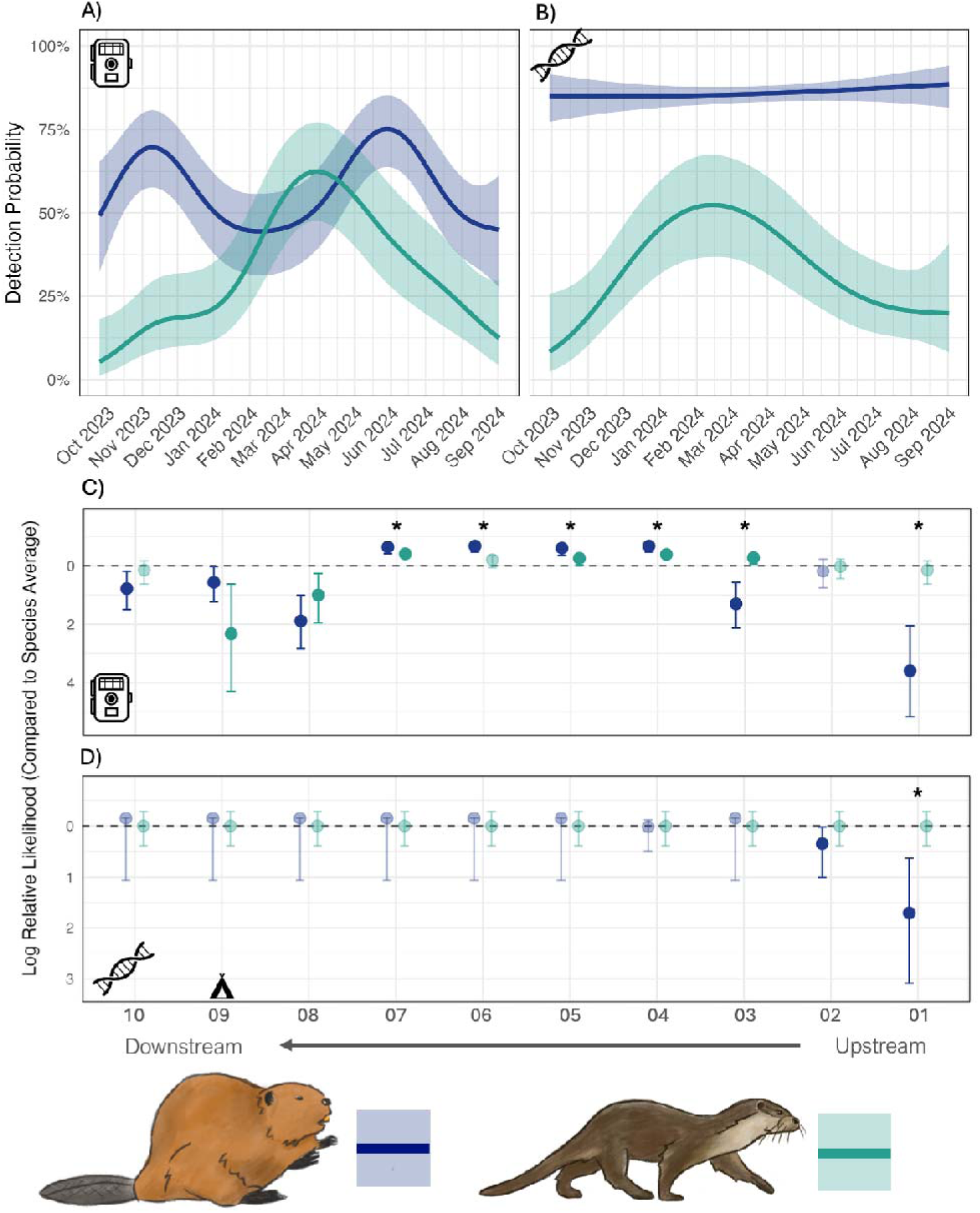
Generalised additive model (GAM) outputs: (A) temporal smooths for camera detection of beavers (purple) and otters (green); (B) temporal smooths for eDNA detection; (C) camera and (D) eDNA site effects. Shaded ribbons and error bars show 95% confidence intervals. Panels C-D show log-relative detection probability relative to each species’ mean across sites (dashed line); faded points do not differ significantly from the mean, and asterisks mark sites where beaver and otter relative detection differ significantly. Camera data were aggregated weekly and eDNA monthly. Site was a fixed effect in the camera model and a random effect in the eDNA model (Supporting Methods S1).

Both species were detected by both methods at every enclosure site. Camera detection was strongly spatially structured (significant site and species-specific site effects; adj. R² = 0.47; Fig. 3C). Beavers were most often recorded at mid-site cameras (sites 4-7), with fewer detections downstream and at site 1. Otters also peaked mid-site but had the lowest detections at the lodge (site 9). Relative detection differed significantly between species at half of the cameras, with otters more detectable at the inflow (site 1) and large pond (site 3), suggesting species-specific space use or avoidance.

eDNA showed limited spatial structure (Fig. 3D). The site-level smooth was significant for beavers (edf = 6.29, χ² = 23.70, p < 0.01), with lower detection at the upstream sites 1 and 2, but not for otters (edf < 0.01, χ² < 0.01, p = 0.96), whose detections were homogeneous across the enclosure. Beaver eDNA was detected at all downstream sites (up to 3.5 km) in three of the four sampling months, up to ∼2 km in August. Otter eDNA was patchier: detected at all downstream sites in February, at none in November, and only at the site 50 m from the enclosure in May and August.

### Environmental and behavioural drivers of eDNA detectability

Drivers of eDNA detection differed between species. For beavers, the weighted-activity model outperformed the visits model (ΔLOOIC = 9.0); for otters the two were equivalent (ΔLOOIC ≈ 0), so the simpler visit-based model was retained. For beavers, fixed effects explained most of the variance (marginal R² = 0.38; conditional R² = 0.39). For otters, fixed effects explained little (marginal R² = 0.15), and the month random effect substantially increased explanatory power (conditional R² = 0.38).

For beavers, weighted activity had a strong positive effect (Fig. 4A) and distance upstream of the lodge a negative effect, indicating greater detection downstream. Proportion of locomotion behaviour had a weak negative effect, with a credible interval only slightly overlapping zero; all other covariates overlapped zero.

**Figure 4:**
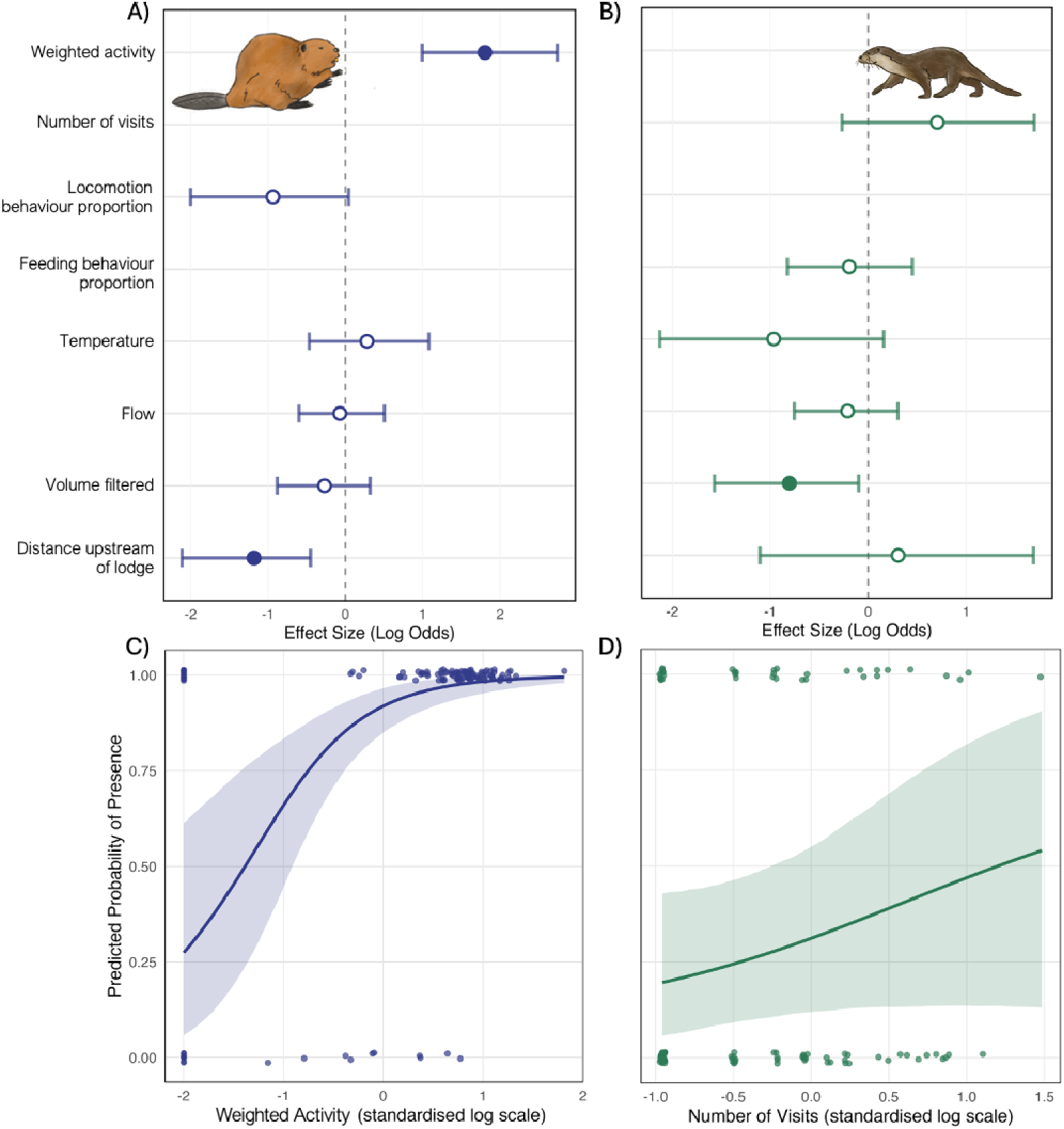
Predictors of beaver (A) and otter (B) eDNA detection: points show posterior effect sizes from Bayesian logistic regressions with 95% credible intervals; filled points exclude zero. Predictors include: weighted activity (visits at or upstream of the sample in the preceding 30 days, weighted towards visits within 7 days or 200 m upstream); number of visits (at the sampling location in the previous 30 days); locomotion and feeding (proportion of visits in the 30 days before sampling that included that behaviour); water temperature and flow (at time of sampling); filtered volume; distance from lodge (positive upstream, negative downstream). Partial effects for the primary activity predictor on eDNA detection are shown for beavers (C, weighted activity) and otters (D, number of visits), with predicted detection probability (line ± 95% CrI) and observed presence-absence data.

For otters (Fig. 4B), visit frequency had a positive effect whose credible interval overlapped zero, and filtered volume had a clear negative effect on eDNA detection. No other predictors had clear effects, although temperature showed a weak negative trend. Partial-effects plots (Fig. 4C-D) show beaver eDNA detection rising sharply with weighted activity but otter detection rising only weakly with visits. High uncertainty and small effect sizes indicate limited support for strong activity-detection relationships in otters.

## Discussion

We show that eDNA and camera traps capture distinct ecological signals for semi-aquatic mammals and the wider vertebrate community. Beaver eDNA detections reflected sustained interaction with aquatic environments, recent activity and downstream DNA transport, whereas otter eDNA detections were weaker, more temporally variable and less tightly coupled to local camera activity. Method complementarity therefore arises not simply from differences in detection probability, but from species-specific processes that determine when, where and how DNA is deposited and detected.

### Complementary detection biases of eDNA and camera traps

eDNA and camera traps captured 68 taxa from overlapping but distinct vertebrate communities, with only 54% of the terrestrial and semi-aquatic vertebrates detected by both methods and no correlation in per-species detection probability between methods. eDNA detected more mammal and bird taxa than cameras and additionally characterised the fish community. These differences reflect well-established biases: cameras preferentially detect larger, ground-active species moving through a restricted field of view (Burton et al., 2015; Caravaggi et al., 2020), whereas eDNA integrates signals shed across the wider landscape and transported through water, shaped by shedding rates, hydrology and environmental conditions (Deiner et al., 2016).

Species-level examples illustrate these differences. American mink (*Neogale vison*) were detected repeatedly by cameras but never by eDNA, consistent with difficulties detecting mustelids with aquatic eDNA (Croose et al., 2023; Di Girolamo et al., 2024). By contrast small mammals such as shrews (*Sorex* spp.) were detected only by eDNA, consistent with better eDNA detection of small-bodied, terrestrial and aerial taxa (Leempoel et al., 2020; Cowgill et al., 2026), a bias likely amplified here because cameras faced the water. Nonetheless, beavers were consistently detected by both methods, reflecting their extensive water contact and strong DNA shedding into water (Broadhurst et al., 2021; Burgher et al., 2024). Otters, despite typically producing weak eDNA signals (Broadhurst et al., 2021; Coutant et al., 2021; Lyet et al., 2021), were detected in over one-third of samples, likely reflecting elevated use of this beaver-modified landscape (Nummi et al., 2019). Detection probabilities are therefore strongly species-dependent, and the two methods provide complementary perspectives on freshwater vertebrate communities.

### Temporal and spatial detection patterns reveal method-specific sensitivities

Camera detections were seasonal for both species, with beaver peaks in November and June and an otter peak in April. eDNA detections showed no temporal variation for beavers but a similar trend to cameras for otters, peaking in February-March.

The November peak observed for beavers reflects intensive autumn caching (Busher et al., 2020) and extended nocturnal activity (Bartra Cabré et al., 2020), behaviours behind the “Beaver Moon”, a colloquial term for the November full moon. The June peak aligns with kit emergence, increased family foraging (Rosell & Campbell-Palmer, 2022). Beaver camera detections were lowest in late winter and early spring, when colder water shortens swimming bouts and increases time in lodges (Bartra Cabré et al., 2020; Rosell & Campbell-Palmer, 2022). A February dam breach following heavy rainfall likely concentrated activity in the lower enclosure, contributing to this pattern. Despite these changes, beaver eDNA detection remained consistently high, suggesting that continuous occupancy and high density (ten individuals) saturated the eDNA signal and masked underlying temporal variation.

For otters, the April peak in modelled camera detections corresponds to seasonal increases in prey availability and accessibility associated with spring spawning and hydrological conditions that concentrate prey (Kloskowski et al., 2013). This is supported by concurrent peaks in eDNA-derived fish diversity and in proportional reads of lamprey (*Lampetra fluviatilis*) and frog (*Rana temporaria*) (Figs S7-8), and by evidence that otters exploit beaver-modified habitats for prey (Tumlison et al., 1982; Brugger et al., 2020). Otter eDNA followed a similar trend, reflecting intermittent site use by the wild population. Similar temporal patterns have been documented in fish communities, where eDNA detections peak with migration and spawning events (Di Muri et al., 2022; Hallam et al., 2023). The earlier eDNA peak (February-March) compared to cameras likely reflects the coarser monthly sampling and activity beyond the camera field of view(Deiner et al., 2016; Lyet et al., 2021). Despite this imperfect overlap, the agreement between methods demonstrates that eDNA can recover seasonal dynamics even for species considered difficult to detect.

Camera detections also varied spatially for both species. Beavers were most frequently detected at mid-enclosure cameras, corresponding to narrow channel sections acting as movement corridors (sites 4-6) and a key feeding and socialising area (site 7; Fig. S11), and least near the inflow (site 1), a less-modified peripheral section they had no need to pass repeatedly. Otters were least detected at the lodge but frequently detected in ponds upstream of dams, where conditions favour prey availability (Brugger et al., 2020). This contrasts with positive beaver-otter associations reported elsewhere (Rosell et al., 2025). This may reflect the spatial resolution considered: otters are attracted to beaver wetlands but not necessarily lodge areas, which in this context was not next to the prey-rich ponds. However, this interpretation is based on limited observations and should be treated cautiously, and relative to the water’s edge may also contribute (Burton et al., 2015; Caravaggi et al., 2020).

In contrast, eDNA detections were largely spatially uniform. Only the upstream inflow showed reduced beaver detection, likely due to lower activity and dilution from incoming high flow (Deiner & Altermatt, 2014; Jane et al., 2015). Elsewhere, uniformity suggests a saturated signal from high beaver density, with continual shedding and transport homogenising DNA across the site (Deiner et al., 2016; Carraro et al., 2020). Beaver DNA was also detected at the furthest downstream site (3.5 km) in three of four sampling months, and to around 2 km in August, supporting kilometre-scale transport (Burgher et al., (Burgher et al., 2024). This seasonal contrast mirrors a study of a Scottish beaver enclosure, in which eDNA was detected up to 5.8 km downstream in winter but under 2 km in summer, tracking seasonal discharge and temperature (Macarthur et al., 2026). Transport distances also vary substantially among systems, depending on factors such as population size and dilution from tributaries (Broadhurst et al., (Broadhurst et al., 2021). The spatial scale that eDNA detections represent therefore depends on season and hydrology as well as the system, with low-flow summer sampling likely to be more localised than winter sampling (Macarthur et al., 2026).

Otter detections similarly showed little spatial structure, but raw eDNA detections suggested irregular occurrence rather than steady downstream accumulation, with upstream positives often preceding downstream negatives (Figure S13). This pattern is consistent with intermittent site use and lower detection probability, although within-sample replication would be needed to separate these from stochastic transport of low-concentration DNA (Burian et al., 2021). Frequent water exchange within this small network of ponds and channels likely reduced spatial structure further. Collectively, eDNA detections were not strongly localised for either species within the enclosure.

### Species-specific environmental and behavioural drivers of eDNA detectability

Species-specific models revealed contrasts in how activity influences eDNA detections. For beavers, detection increased with the weighted activity score (marginal R² = 0.38) and declined with distance upstream of the lodge, indicating stronger signals near or downstream this likely hotspot of DNA shedding. The weighted metric outperformed visit frequency, suggesting that recent, proximal activity best predicts detection, consistent with waterhole studies showing that mammal eDNA detection is driven by recent visitation and water contact (Farrell et al., 2022; Mas-Carrió et al., 2022). However, the high detectability also reflects the enclosure context, where near-continuous water contact and a consistently high population density likely promoted DNA accumulation. In contrast, otter eDNA was only weakly related to camera-derived activity: the weighted activity score provided little improvement over visit frequency and marginal R² was low (0.16). Variation was instead more strongly associated with month, reflecting temporal variation in site use alongside seasonal drivers such as prey availability and rainfall (Barnes et al., 2021; Curtis et al., 2021; Xu & Nukazawa, 2025). Otter signals are therefore less tightly coupled to local activity, likely due to intermittent water contact, lower density and off-camera activity, as is typical of mustelids and other carnivores (Harper et al., 2019; Goralczyk et al., 2025). eDNA detectability of wild populations likely depends on how consistently species interact with water and remain within sampled catchments.

Behaviours involving greater water contact, such as swimming or defecation, were expected to increase DNA deposition (Harper et al., 2019), yet behavioural variables explained little variation for either species. For beavers, the proportion of locomotion showed a weak negative association with detection, although the credible interval overlapped zero. Since behaviours were modelled as proportions, this may indicate greater DNA deposition during longer-duration behaviours such as feeding or grooming, although no individual behaviour showed a clear independent effect. This would be in line with experimental evidence that shedding increases with the duration and intensity of water interaction (Sauseng & Schenekar, 2025). For otters, no behavioural variables were informative, consistent with intermittent water contact and spraint deposition above the waterline(Harper et al., 2019; Sales et al., 2020). This was illustrated by an otter recorded feeding in water two hours before sampling that nevertheless yielded a negative eDNA result, suggesting that even recent or prolonged aquatic activity may not generate detectable signals, potentially due to their hydrophobic fur . Even prolonged aquatic activity may therefore fail to generate detectable signals for this species, potentially due to their hydrophobic fur (Kruuk, 2006) or limited cell loss (Sauseng & Schenekar, 2025). These results suggest that while behaviour may influence eDNA release indirectly through water-contact duration, species-specific shedding constraints are more important factors.

The only clear fixed effect for otter eDNA detection was a negative association with filtered water volume, contrary to the expectation that larger volumes improve detection of rare taxa (Deiner et al., 2015; Hunter et al., 2019; Bessey et al., 2020). This was unlikely to be driven by sequencing depth or overall biodiversity recovery, as volume showed no association with total reads or fish richness, and a weak positive association with vertebrate richness (Fig. S14). Beaver engineering can create spatial variation in turbidity (White et al., 2025), and under turbid conditions filters may capture more DNA per litre despite lower volumes, since DNA binds to suspended material (Williams et al., 2017). Alternatively, otters may favour beaver ponds where low flow and elevated dissolved organic carbon reduce filtration volumes (Puttock et al., 2017; Capo et al., 2020). Turbidity and dissolved organic carbon were not measured here and warrant investigation. More broadly, integrating mammal eDNA with telemetry-derived movement and water-contact behaviour could clarify how habitat use, shedding dynamics and environmental conditions interact to shape detection patterns (Kessler et al., 2020; Dunn et al., 2023).

### Conclusions and Recommendations

Across a year of monitoring, eDNA and camera traps captured different dimensions of behaviour and habitat use, and mammal detectability in freshwater systems was species-specific, shaped by activity, water interaction and temporal dynamics. Integrated monitoring is therefore required to understand species’ occupancy and use of freshwater habitats. Our results highlight several considerations for integrating these methods:

1. ***Match tools to ecological processes:*** Cameras resolve fine-scale behaviour and space use, whereas eDNA captures presence and movement through water, detecting taxa and temporal patterns outside the camera’s field of view and providing broader insight into aquatic vertebrate communities.
2. ***Account for species-specific detectability:*** Beavers showed strong activity-detection relationships, whereas otter eDNA reflected broader seasonal dynamics. Shedding rates, water interaction, population density and behaviour can influence eDNA detection as strongly as the monitoring method itself.
3. ***Integrate spatial footprints:*** Cameras provide point-based detections while eDNA integrates signals across the wider site, producing relatively uniform fine-scale spatial patterns.
4. ***Align temporal scales:*** Cameras capture discrete, time-stamped behavioural events, while eDNA provides time-integrated presence but can still resolve clear seasonal trends. Combining both provides a more complete understanding of activity patterns and site use.

Monitoring strategies should therefore be tailored to species ecology and the ecological processes of interest. For semi-aquatic mammals, eDNA is best interpreted as a signal of water-use intensity rather than local site occupancy, while cameras more effectively resolve fine-scale space use and behavioural context. Recognising these complementary signals enables more accurate inference and strengthens integrated monitoring. However, a key limitation of our study is the enclosed system, which ensured species presence and likely elevated detection probabilities relative to open systems. While this enabled strong inference on activity-eDNA relationships, caution is needed when extrapolating to lower-density or more spatially variable populations.

## Acknowledgements

We thank Graham Sellers for bioinformatics support, Rob Donnelly for laboratory support, and all those who assisted with field sampling, particularly Charlie Trotman, Matthew Morgan, Tom Spencer, Angus Monaghan, Clare Collins and Kristy Adaway. This project was funded by Forestry England.

## Data Availability Statement

Data, code, DNA sequences and media files are available via Zenodo DOI 10.5281/zenodo.20827026, and GitHub repository https://github.com/clarecowgill/Beaver-Otter-Detectability-eDNA-and-cameras. DNA extraction and bioinformatics workflow is available at protocols.io: https://doi.org/10.17504/protocols.io.eq2lyqm8mvx9/v1. Raw sequence data are also archived on the NCBI Sequence Read Archive (SRA) under BioProject PRJNA1482380.

