## Supporting Information for "Environmental DNA and camera traps capture different ecological signals of beaver and otter spatial and temporal activity"

### Supporting Material

**Supporting Methods S1. Spatio-temporal detection modelling details**

This section provides additional detail on the structure, fitting, and evaluation of the spatio-temporal Generalised Additive Models (GAMs) used to describe beaver and otter detections from camera traps and eDNA samples.

**Data structure and preprocessing**

Camera detections were filtered to the two focal species. To avoid conflating sampling gaps with true non-detections, known faulty camera deployment periods were excluded prior to aggregation (based on deployment metadata identifying failed deployments: CROP_1001, CROP_1103, CROP_0108, CROP_0208, CROP_1303, CROP_0801- with naming structure being MMSS, month then sample site). After removing these faulty periods, camera detections were aggregated to weekly presence/absence for each species × site combination. Weeks were defined as consecutive 7-day intervals spanning 29 September 2023 to 2 September 2024. For each species × site × week, detection was coded as 1 if at least one detection occurred and 0 otherwise. This approach ensured that zeros represent weeks with confirmed operational coverage (following the removal of faulty deployment periods), rather than missing effort.

eDNA detections were analysed at the level of individual monthly samples. For each sample, detections for beaver and otter were coded as binary presence/absence (1/0). Only enclosure sites (01-10) were used in the spatio-temporal models to allow direct comparison with camera-trap locations.

Time was represented as a continuous variable computed as the number of days since the first sampling event. Site (camera/eDNA location) was treated as a categorical factor with 10 levels (CROP01-CROP10). Species was treated as a two-level factor.

**Candidate model structures and selection**

Spatio-temporal detection models were fitted using generalised additive models (GAMs) with a binomial error distribution and logit link in *mgcv*. Models were fitted using *REML*, and candidate structures were compared using *AIC*.

##### Camera-trap candidate models (weekly detections) :

Camera-trap candidate models evaluated: (i) site and species effects only, (ii) adding a shared temporal smooth, and (iii) adding species-specific temporal smooths. The best supported model included fixed site effects and species-specific temporal smooths:

detected∼ species ∗ site + 𝑠(time,by= species, 𝑘 = 8)

##### eDNA candidate models (monthly detections) :

For eDNA, several site × species combinations exhibited complete separation (all detections or all non-detections). Including site as a fixed factor produced unstable estimates. Therefore, site was modelled using a penalised random-effect smooth. Six candidate eDNA models were evaluated, representing combinations of species effects, site random effects, shared versus species-specific temporal smooths, and shared versus species-specific site effects. The best supported model was:

detected∼ species + 𝑠(time,by= species, 𝑘 = 4) + 𝑠(site,by= species,bs = "𝑟𝑒")

This structure accommodates species-specific seasonal patterns while allowing site-level deviations to shrink toward the species mean where data are limited.

**Smoothing structure and basis dimension**

Temporal smooths were fitted using thin-plate regression splines (default in the *mgcv* R package). Basis dimension (*k*) was chosen to reflect temporal resolution and sample size (*k* = 8 for weekly camera data; *k* = 4 for monthly eDNA). Site effects were fitted as penalised random-effect smooths (bs = "re"), equivalent to species-specific random intercepts with shrinkage. Basis adequacy and potential overfitting were checked using *gam.check(),* including the k-index and residual diagnostics.

Prediction and extraction of effects

Temporal predictions were generated over evenly spaced time points spanning the observed study period. Predictions were generated for each species and then averaged across sites to provide species-level temporal trends. Confidence intervals were computed from ±1.96 × SE on the link scale and back-transformed to probabilities.

Site effects were extracted on the link scale as log-relative detection probability per species. For camera-trap models, site effects were obtained from model-predicted detection probabilities for each species × site combination and expressed relative to the species-specific mean detection probability. For the eDNA model, site effects were derived from the species-specific random-effect smooth terms, which represent deviations from the species mean on the logit scale.

**Exploratory proportional-read model (eDNA signal distribution)**

To explore whether relative eDNA signal distribution varied across space and time beyond binary detection outcomes, we additionally modelled proportional read counts for the focal mammals. For each sample, proportional reads were calculated as the number of reads assigned to beaver or otter divided by the total reads assigned to all detected mammal taxa in that sample. Proportions were modelled using a quasi-binomial GAM with a logit link (to account for overdispersion):

proportion∼ species + 𝑠(time,by= species, 𝑘 = 8) + 𝑠(site,by= species,bs = "𝑟𝑒")

The fitted trends and diagnostics are shown in Figure S3. As proportional read counts reflect relative signal composition within samples rather than detection probability, this analysis was treated as exploratory and is not used for primary inference in the main text.

**Supporting Methods S2. Bayesian models of predictors of eDNA detection**

**Model structure**

To quantify how eDNA detection probability varied with camera-derived activity/behaviour and environmental covariates, we fitted Bayesian logistic regression models separately for beaver and otter using *brms*. The response was binary eDNA detection (1 or 0) at each sample. Sampling month was included as a random intercept to account for repeated sampling across time. Predictors were z-standardised prior to modelling. Collinearity was assessed using Pearson correlations and variance inflation factors; predictors with |r| > 0.7 or VIF > 3 were not included together.

**Priors**

We used weakly informative priors so that estimates were guided by sensible expectations but driven primarily by the data. For each species, the intercept prior was centred on the typical eDNA detection rate observed across the study, transformed to the logit scale (beaver: ~85% detection; otter: ~30% detection). This helped provide reasonable starting values for the models without constraining results. All predictor effects were assigned Normal(0, 1.5) priors. The standard deviation of the month-level random effect was assigned a Student-t(3, 0, 2.5) prior.

**Fitting and inference**

Models were fitted with four chains of 4,000 iterations (2,000 warm-up) and adapt_delta = 0.99. Model convergence was assessed using standard Markov chain Monte Carlo diagnostics, including the potential scale reduction factor (𝑅), effective sample sizes, and visual inspection of trace plots. All parameters showed 𝑅 < 1.01 and adequate sample sizes. Posterior predictive checks were used to evaluate model fit.

**Model comparison and predictor selection**

Two candidate activity structures were compared per species: (i) visit frequency in the 30 days prior to sampling, and (ii) the weighted upstream activity score described in the main text. Candidate models were compared using leave-one-out cross-validation (LOO). Predictors were retained when inclusion improved predictive performance (ΔELPD > 2) or when ecological rationale justified retention despite minor decreases in predictive fit (as noted in the main text).

Full diagnostics, priors, and model comparison outputs are provided in Figs S4-5 and Table S3.

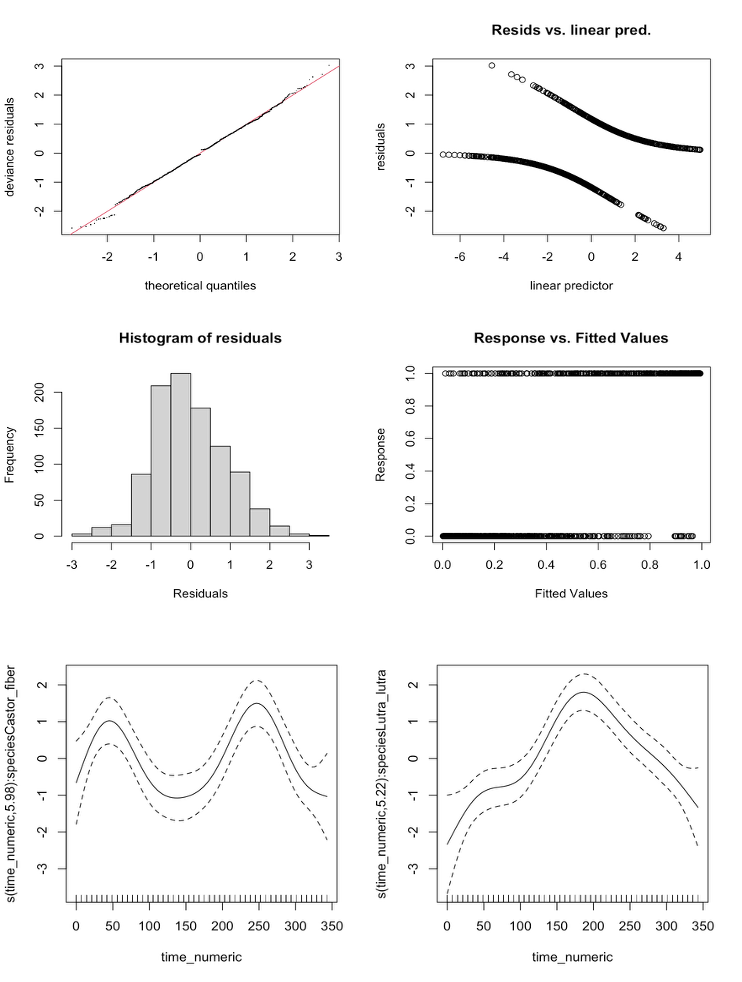

**Figure S1.** Diagnostic plots for binomial GAMMs fitted to weekly camera-trap detections of beavers and otters.Panels show (top left) quantile-quantile plots of deviance residuals, (top right) residuals versus linear predictor, (middle left) residual histograms, and (middle right) observed responses versus fitted values. Bottom panels show species-specific temporal smooths (±95% confidence intervals) for beavers (Castor fiber) and otters (Lutra lutra). Models used a binomial error distribution with logit link and included species-specific temporal smooths and fixed site effects (detected ~ species × site + s(time, by = species, k = 8)), fitted using REML. Diagnostics indicate acceptable residual behaviour and well-resolved seasonal trends.

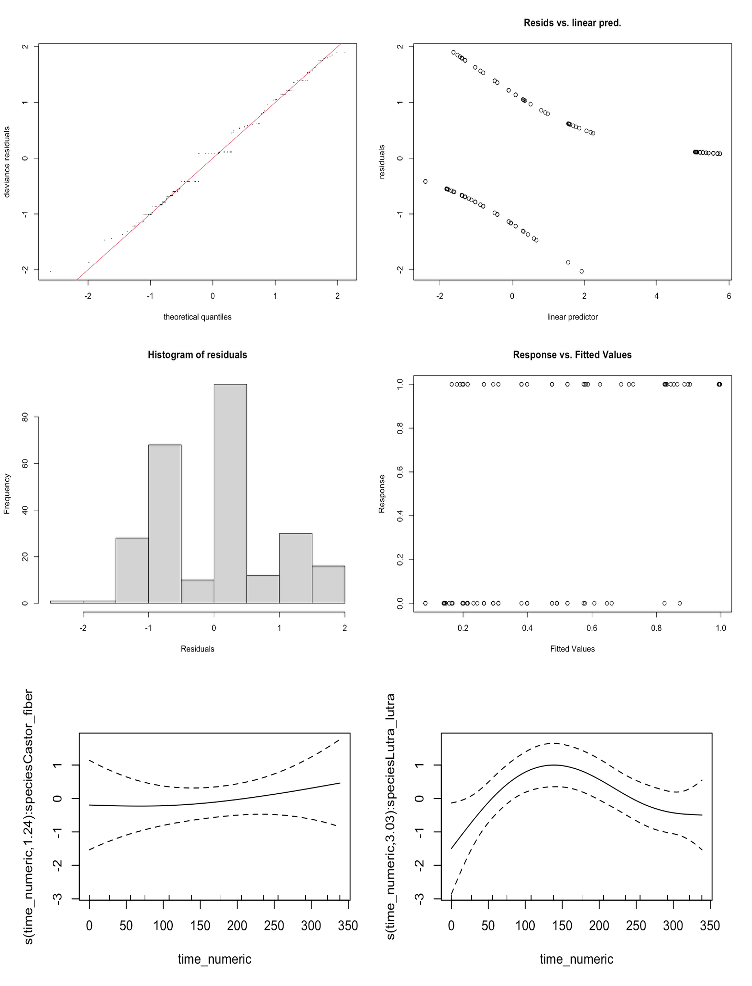

**Figure S2.** Diagnostic plots for binomial GAMMs fitted to monthly eDNA detections of beavers and otters. Panels show (top left) quantile-quantile plots of deviance residuals, (top right) residuals versus linear predictor, (middle left) residual histograms, and (middle right) observed responses versus fitted values. Bottom panels show species-specific temporal smooths (±95% confidence intervals). Models used a binomial error distribution with logit link and included species-specific temporal smooths and site as a penalised random-effect smooth to address separation (detected ~ species + s(time, by = species, k = 4) + s(site, by = species, bs = "re")), fitted using REML. Diagnostics indicate adequate model fit and capture contrasting seasonal dynamics between species.

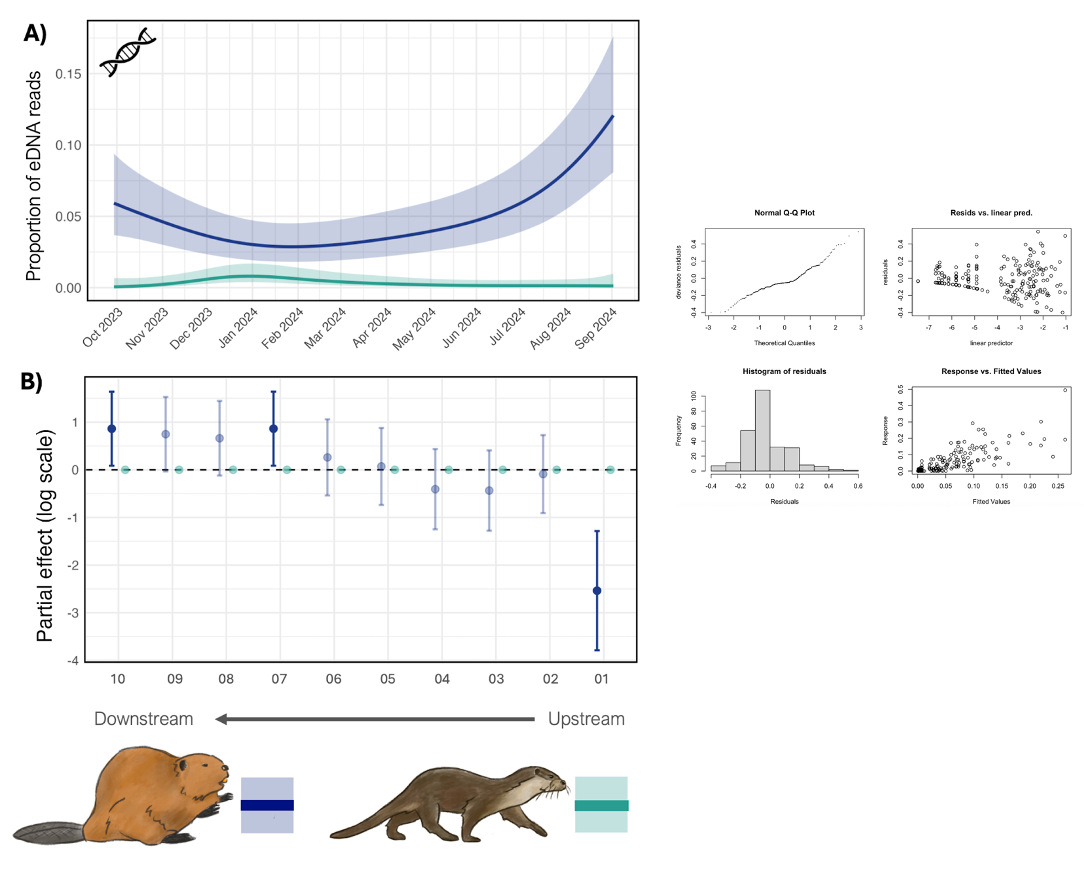

**Figure S3.** Exploratory proportional-read GAM for beaver and otter eDNA. (A) Species-specific temporal smooths showing the proportion of eDNA reads assigned to beaver (*Castor fiber*, blue) and otter (*Lutra lutra*, green) relative to all detected mammal reads per sample. Lines show fitted smooths from a quasi-binomial generalised additive model (GAM) with 95% confidence intervals. (B) Site-level partial effects (log scale) from species-specific random-effect smooths, ordered from upstream (site 01) to downstream (site 10).

Proportions were modelled using a quasi-binomial GAM (*mgcv*) with the structure:
*proportion* ~ *species* + *s*(time, by = species, k = 8) + *s*(site, by = species, bs = "re").

Proportional beaver reads showed strong temporal and spatial structure (temporal: edf = 3.66, F = 18.63, *p* < 0.001 spatial: edf = 8.58, F = 9.98, *p* < 0.001 whereas otter proportional reads showed weak or no structure (temporal: edf = 3.44, F = 2.02, *p* = 0.092; spatial: edf < 0.01, *p* = 0.97). The model explained 75.3% of deviance (adjusted R² = 0.63; *n* = 260). Diagnostic plots (right) show no major violations of model assumptions.

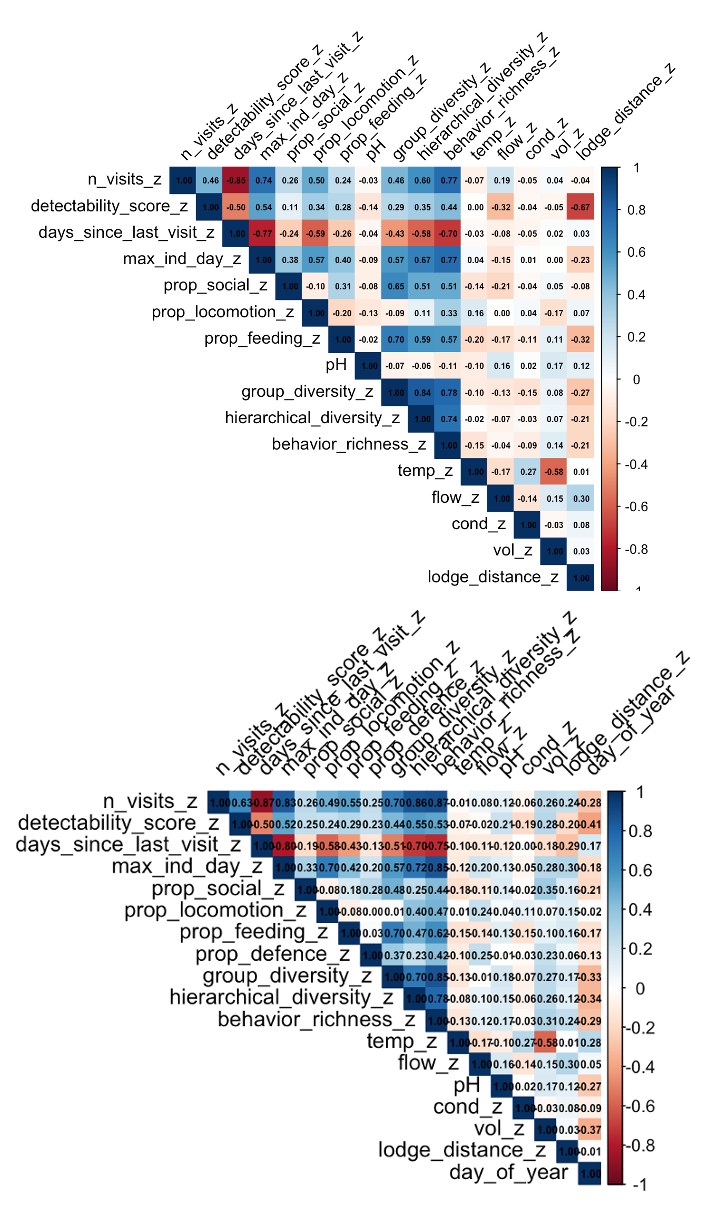

**Figure S4.** Pairwise correlation matrices of standardised behavioural and environmental predictors included in eDNA detectability models for beavers (top) and otters (bottom). Colours indicate Pearson correlation coefficients (r), with values shown in each cell. Variables were z-transformed prior to analysis, and correlations were used to assess collinearity and inform model selection.

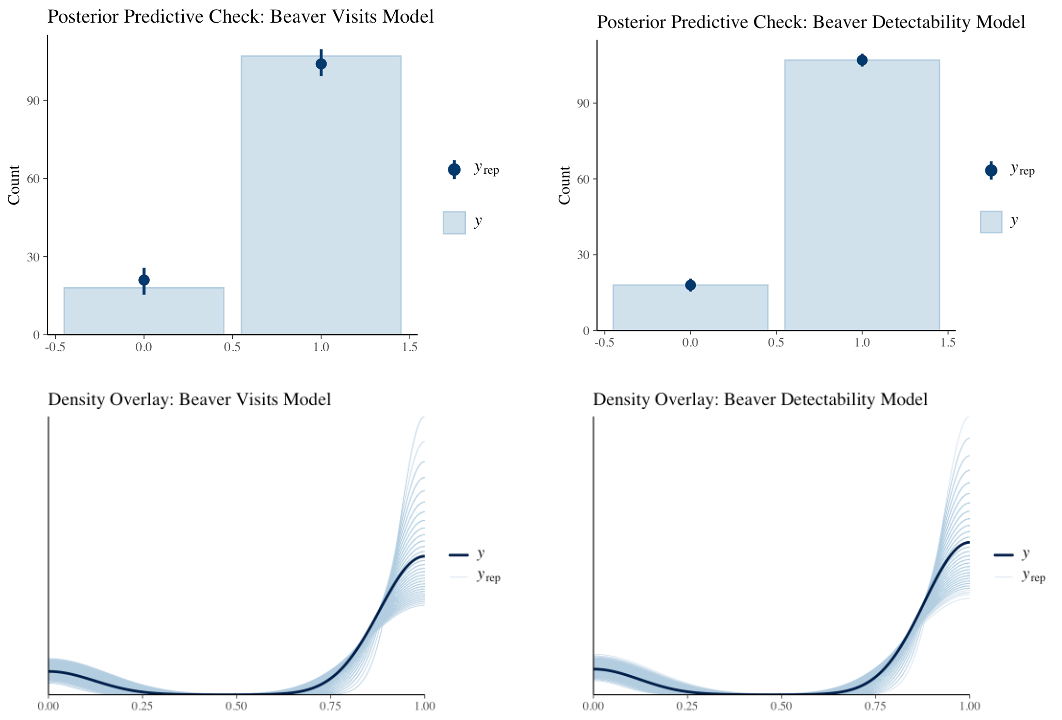

**Figure S5.** Bayesian diagnostics for beaver eDNA detection models. Diagnostics for two Bernoulli models (logit link) using alternative activity metrics: number of camera visits (left) and spatio-temporal weighted activity (right). Fixed effects had Normal (0, 1.5) priors, the intercept had a Normal (1.74, 1) prior (~85% baseline detection probability), and a month random effect used a Student-t (3, 0, 2.5) prior. Trace plots, posterior predictive checks, and R-hat values indicated good convergence and fit.

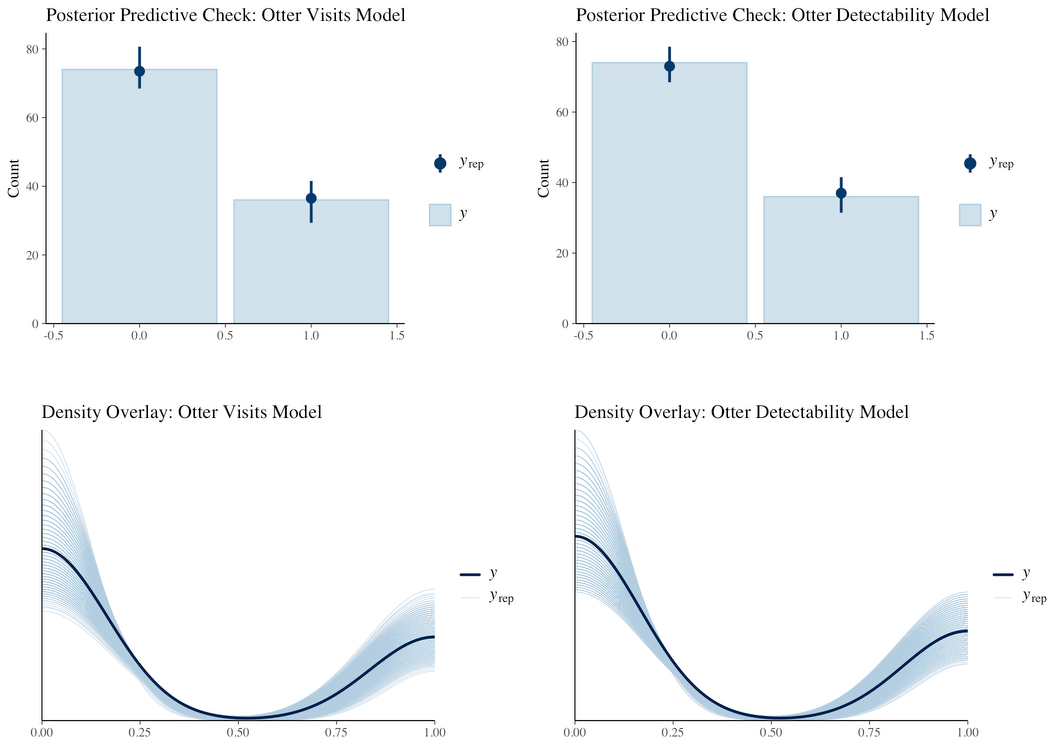

**Figure S6.** Bayesian diagnostics for otter eDNA detection models. Diagnostics for two Bernoulli models (logit link) using alternative activity metrics: number of camera visits (left) and spatio-temporal weighted activity (right). Fixed effects had Normal (0, 1.5) priors, the intercept had a Normal (−0.85, 1) prior (~30% baseline detection probability), and a month random effect used a Student-t (3, 0, 2.5) prior. Diagnostics indicated good convergence and model fit.

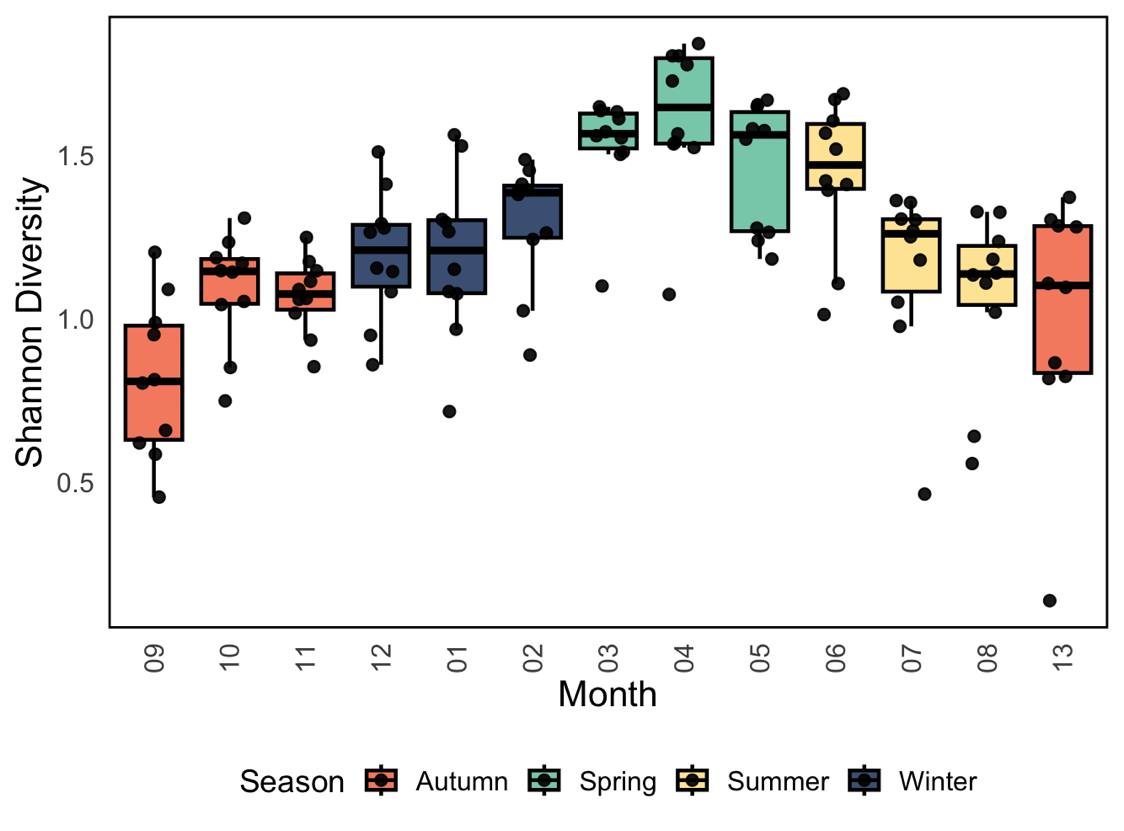

**Figure S7:** Fish Shannon’s Diversity calculated from proportional read counts within each water sample. Each point is a sample, with samples grouped by the sampling month. Box colours indicate the season.

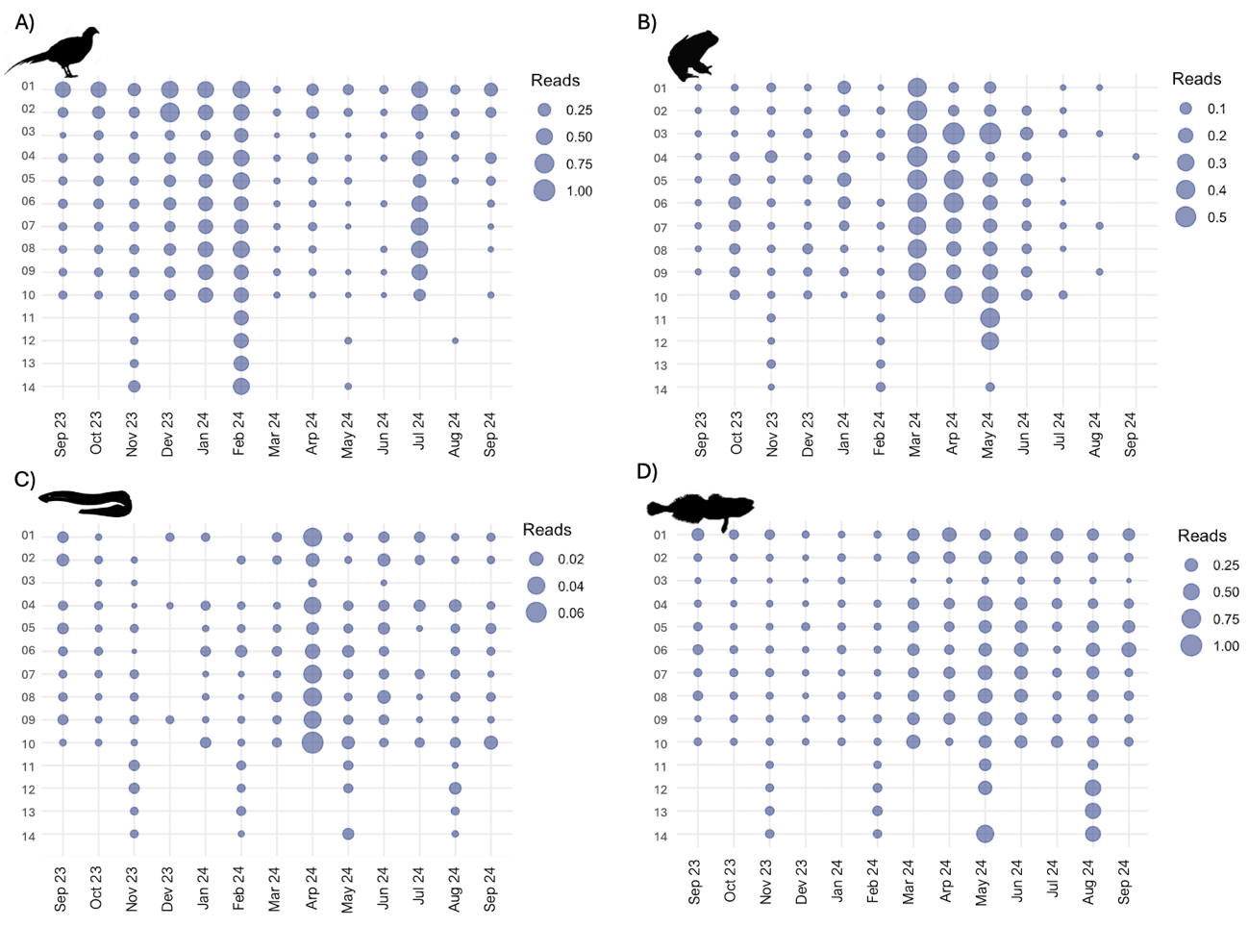

**Figure S8.** Proportional read count bubble plots for each eDNA sample (month along the bottom, site along the y axis) for species which may mask low-concentration species detections or coincide with otter activity peaks. Ordered by site from upstream to downstream (y axis), and by month (x axis). A) *Phasianus colchicus*, B*) Rana temporaria*, C) *Lampetra fluviatilis*, D) *Cottus gobio*.

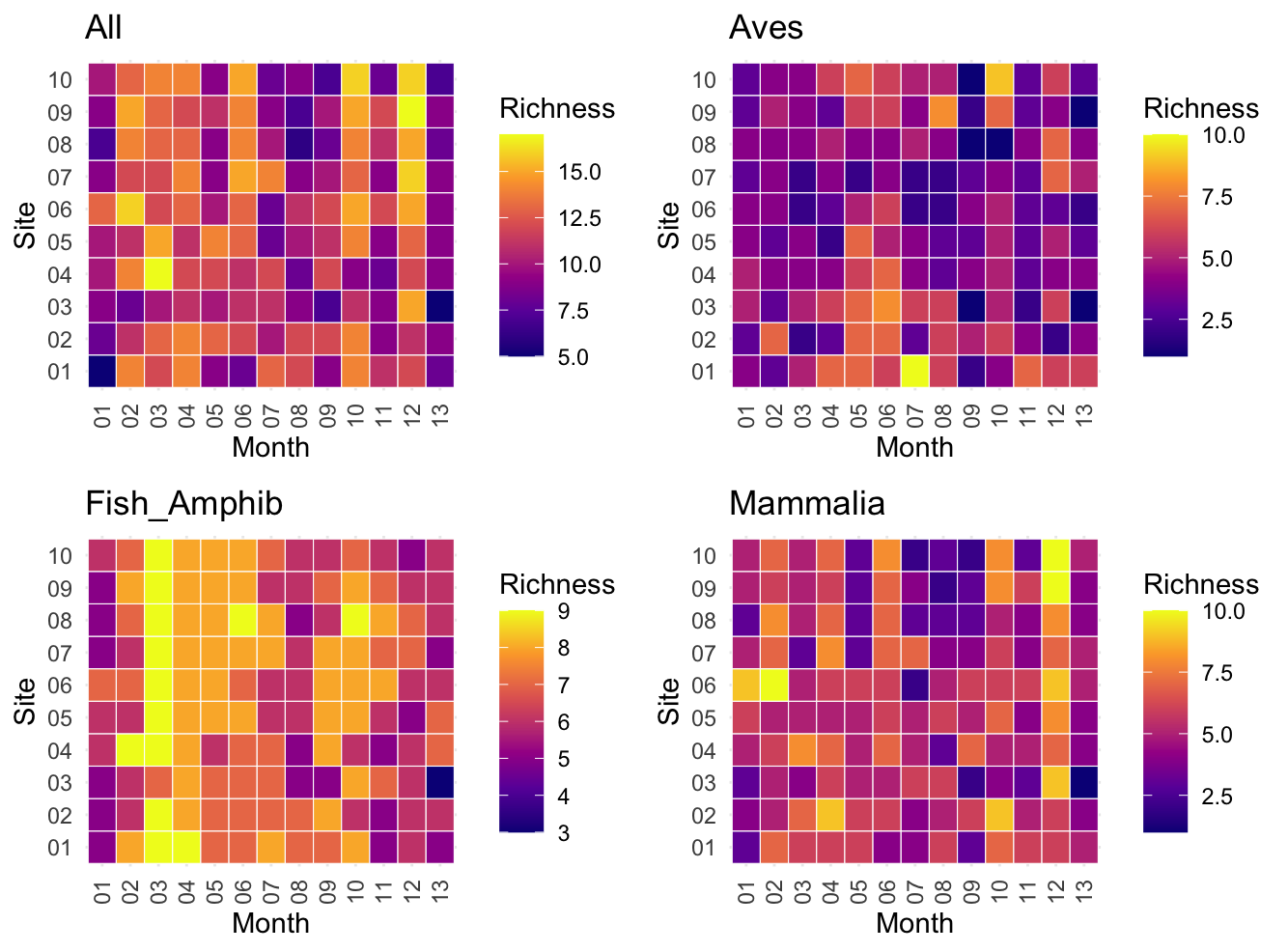

**Figure S9.** Taxonomic richness within each eDNA sample, split by all vertebrates detected, birds (Aves), fish and amphibians, and mammals (Mammalia).

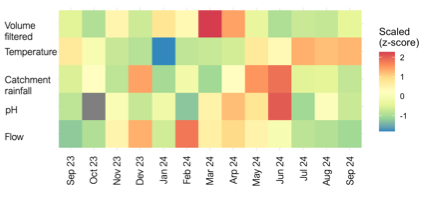

**Figure S10.** Month-level averages for environmental variables, with mean measurements of volume, temperature, pH and flow depicted.

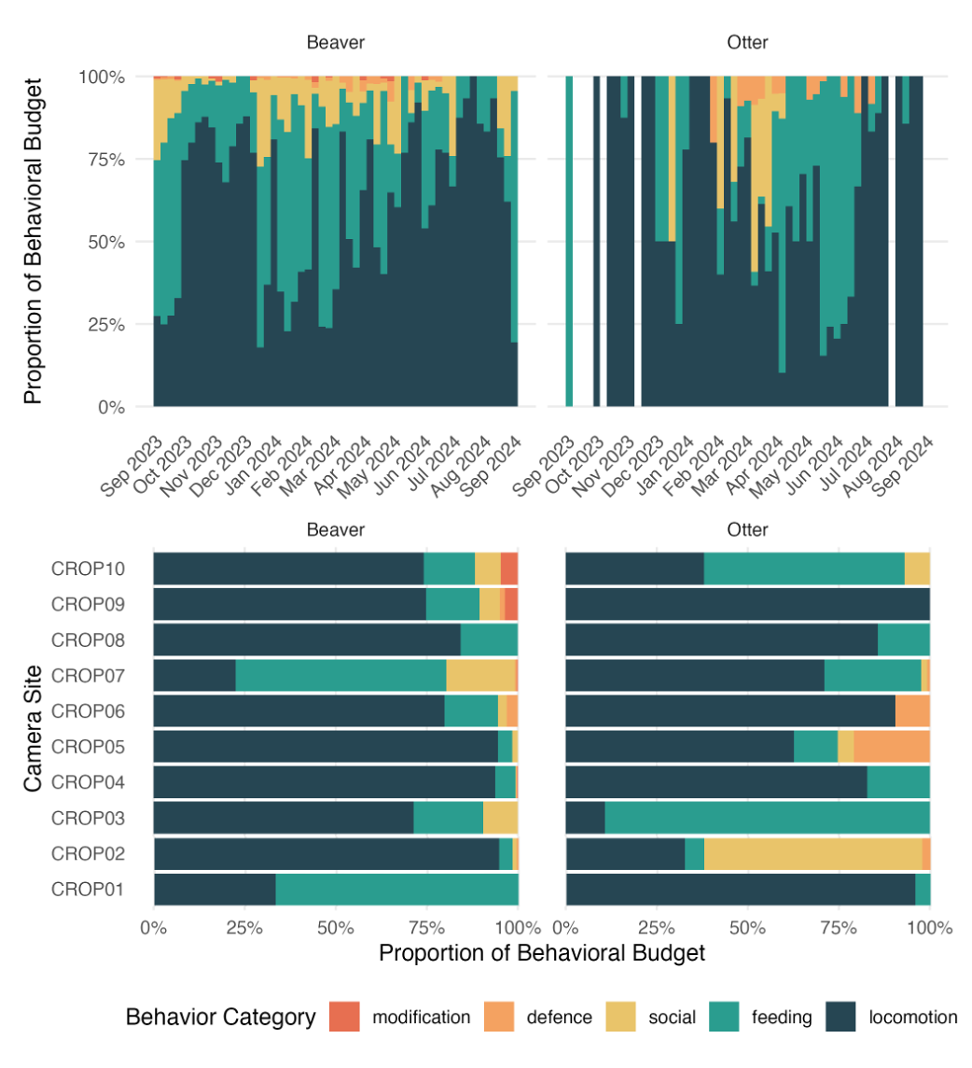

**Figure S11.** Behavioural budgets of otters and beavers per month and site.

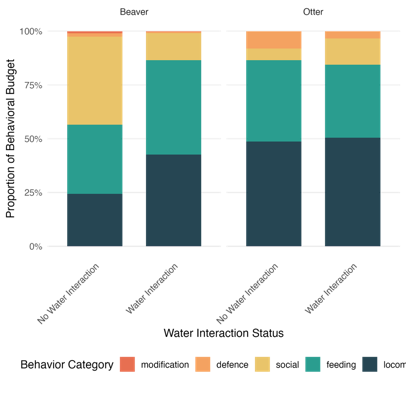

**Figure S12.** Proportion of behaviour classifications that either occurred with contact to the water or without, split across beavers and otters.

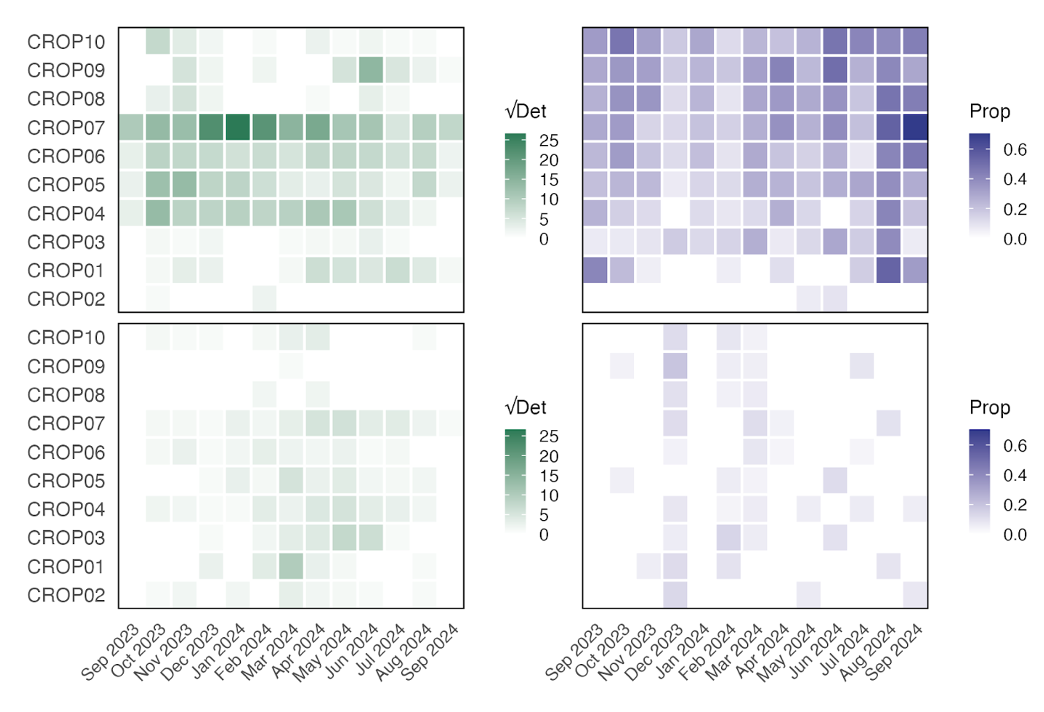

**Figure S13.** Heatmaps of the camera detections (green, left) and eDNA read count proportions (purple, right) for beavers (top) and otters (bottom). Camera detections are coloured according to the number of visits in that month (transformed through square root for comparability), while eDNA detections are coloured according to the proportional read count of beaver or otter.

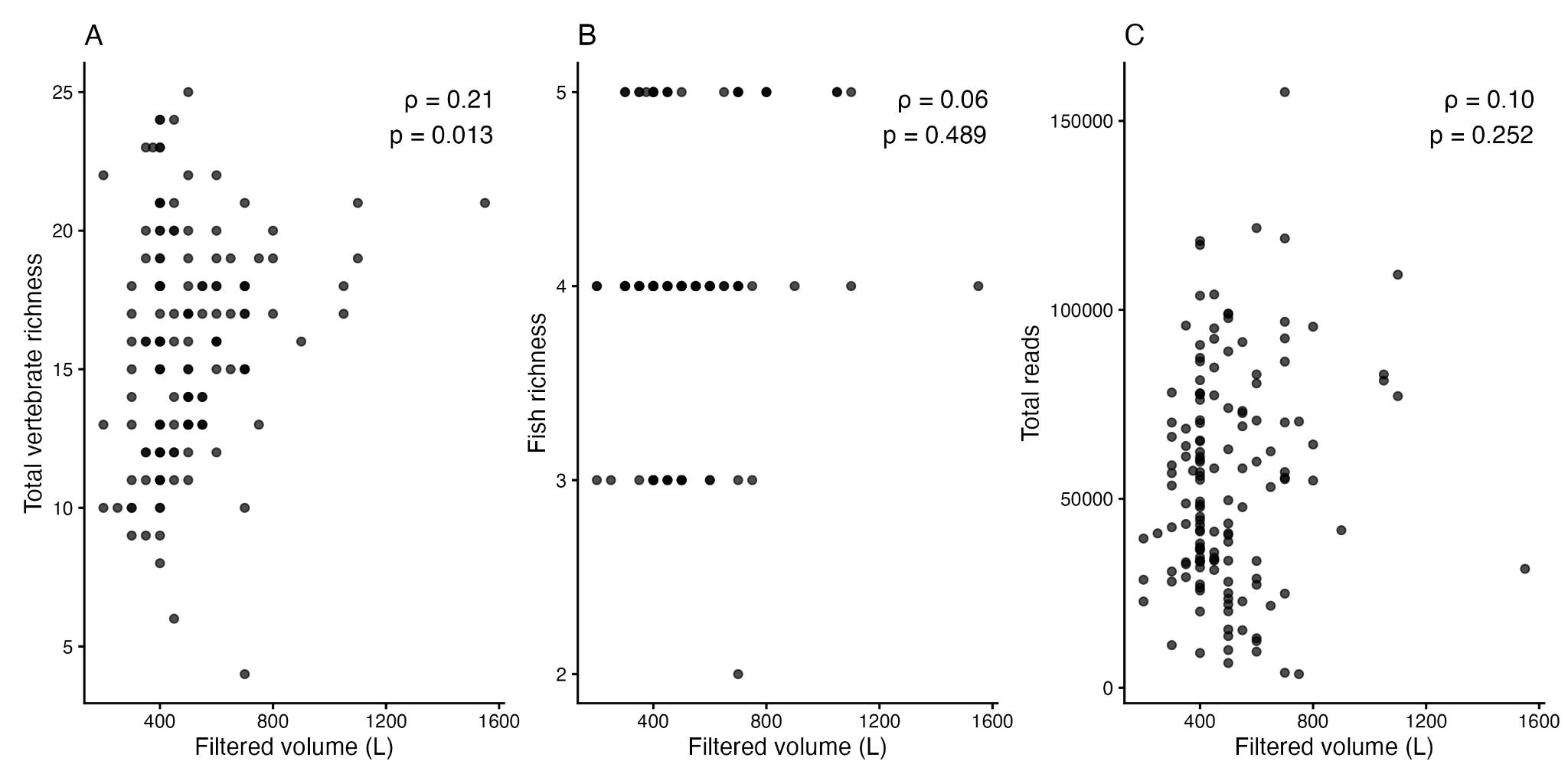

Figure S14. Relationships between filtered water volume and (A) total vertebrate richness, (B) fish richness, and (C) total read counts in Cropton water eDNA samples. Spearman rank correlation coefficients (ρ) and associated p values are shown within each panel. Filtered volume was positively associated with total vertebrate richness, but showed no relationship with fish richness or total read counts, suggesting that the negative association between otter eDNA detection and filtered volume was not driven by reduced sequencing depth or overall biodiversity detection.

**Table S1.** Sampling site descriptions (environmental variables are mean ± SD). Shaded rows are sites downstream of the beaver enclosure.

| **Site ID** | **Description** | **Distance downstream from enclosure top grill.** | **Flow** | **pH** | **Temp** | **Vol** | **Photo** |
| --- | --- | --- | --- | --- | --- | --- | --- |
| 01 | **Top grill.** The furthest point upstream in the enclosure, sampling the water flowing in through the fencing/ grill. | 0 m | 0.47 ± 0.42 | 7.75 ± 0.22 | 10.46 ± 4.06 | 592.31 ± 256.46 | 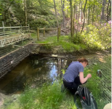 |
| 02 | **North island, abandoned lodge.** Low flow area close to the centre of the large pond. | 100 m | 0.01 ± 0.02 | 7.71 ± 0.25 | 10.66 ± 4.39 | 500.00 ± 229.13 | 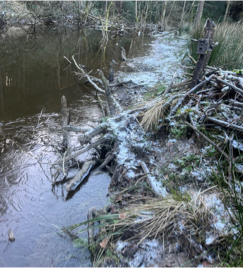 |
| 03 | **Large dam, north.** Shallow, low flow area of the beaver pond. Dam structure is quite low, with grassy margins. | 180 m | 0.01 ± 0.02 | 7.60 ± 0.14 | 11.98 ± 5.62 | 392.31 ± 107.72 | 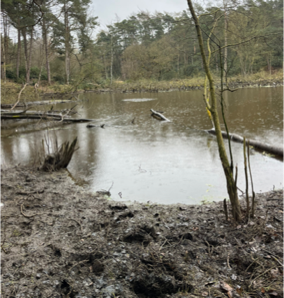 |
| 04 | **Large dam, south.** Sampling the pool downstream of the tallest section of the large dam. A visible beaver slide to move around the dam around 2m from the sampling point. | 140 m | 0.13 ± 0.15 | 7.58 ± 0.23 | 10.51 ± 4.13 | 480.77 ± 227.80 | 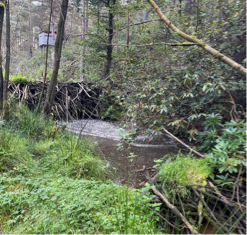 |
| 05 | **Middle dam.** Moderate-sized leaky dam across the beck. Relatively high water flow area. Known location entering and exiting water to move around the dam structure. | 330 m | 0.54 ± 0.28 | 7.65 ± 0.23 | 10.37 ± 4.15 | 496.15 ± 133.01 | 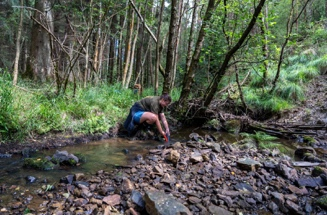 |
| 06 | **Woodland meanders.** Shallow, babbling area just downstream of a meandering section of the brook. Evidence of small dam structures in the immediate area upstream. Downstream of this point is a man-made dam structure. Entry / exit point for beavers. | 530 m | 0.31 ± 0.25 | 7.59 ± 0.22 | 10.34 ± 4.13 | 592.31 ± 320.06 | 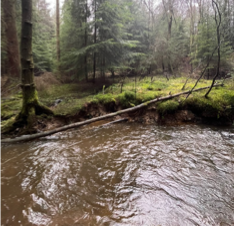 |
| 07 | **Flooded woodland.** Edge of a large beaver pond. Many signs of feeding and felling in the nearby water and woodland. | 650 m | 0.03 ± 0.03 | 7.54 ± 0.25 | 10.45 ± 4.25 | 469.23 ± 123.39 | 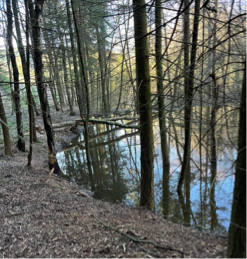 |
| 08 | **New dam.** Large dam established around 4 months prior to the first sampling. Sampling downstream, moderate flow. | 680 m | 0.06 ± 0.04 | 7.55 ± 0.34 | 10.48 ± 4.08 | 461.54 ± 117.53 | 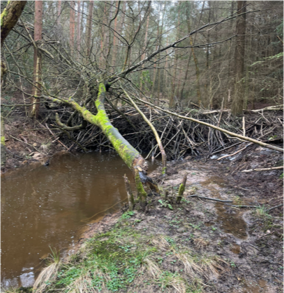 |
| 09 | **Lodge.** Location of the lodge used by individuals throughout the time of sampling. Sampling immediately downstream. | 725 m | 0.03 ± 0.04 | 7.63 ± 0.35 | 10.74 ± 4.19 | 475.00 ± 123.32 | 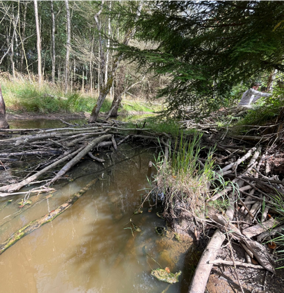 |
| 10 | **Bottom dam.** Low, wide dam across the bottom fence-line of the site. Dam was relatively small at the beginning of sampling, and was extended throughout the year. Just north of here and the lodge was an extensive area of felling and feeding not captured on our cameras. | 775 m | 0.04 ± 0.03 | 7.62 ± 0.46 | 10.90 ± 4.48 | 453.85 ± 121.56 | 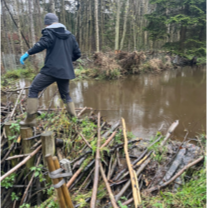 |
| 11 | **Downstream, enclosure.** Outside of the enclosure but within 100m of the fenceline. Low flow meandering stream. Some evidence of a potential escapee at some point during the year- beaver absence not guaranteed at this location. | 850 m | 0.10 ± 0.11 | 7.67 ± 0.25 | 10.85 ± 4.17 | 575.00 ± 221.74 | 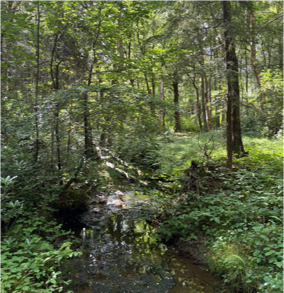 |
| 12 | **Downstream, footbridge.** Further downstream from CROP11, sampled close to a footbridge. Stream channel < 3m wide, grassy margins and woodland cover. | 1650 m | 0.41 ± 0.38 | 7.74 ± 0.24 | 10.53 ± 3.42 | 475.00 ± 64.55 | 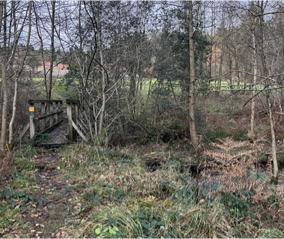 |
| 13 | **Downstream, before confluence.** Meander in the woodland stream, around 2 km downstream of the enclosure. Downstream of this point Sutherland Beck joins Cropton Beck. | 2900 m | 0.23 ± 0.15 | 7.69 ± 0.19 | 9.67 ± 4.45 | 566.67 ± 57.74 | 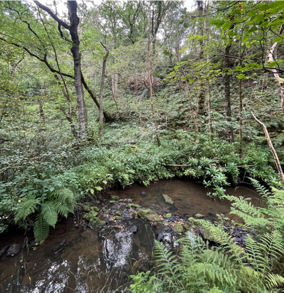 |
| 14 | **Downstream, road bridge.** Around 3.5 km  downstream of the enclosure bottom fenceline. Also downstream of the confluence (stream at this point is Cropton Beck). Shallow water and grassy margins. | 4000 m | 0.09 ± 0.08 | 7.82 ± 0.28 | 10.57 ± 3.87 | 600.00 ± 81.65 | 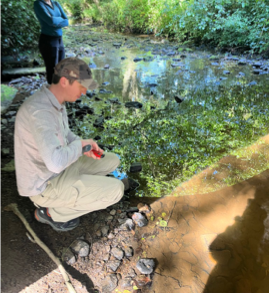 |

**Table S2.** Taxa removed entirely from the eDNA dataset by the relative-abundance filter, which removed detections accounting for less than 0.05% of a sample’s total reads. For each taxon, the number of samples in which it was detected, its total reads and its maximum reads in a single sample after LOD filtering are shown.

| Species | Samples detected | Total reads | Max reads | Taxonomy |
| --- | --- | --- | --- | --- |
| Myotis_mystacinus | 1 | 58 | 58 | d__Eukaryota; p__Chordata; c__Mammalia; o__Chiroptera; f__Vespertilionidae; g__Myotis; s__Myotis_mystacinus |
| Lepus_timidus | 1 | 34 | 34 | d__Eukaryota; p__Chordata; c__Mammalia; o__Lagomorpha; f__Leporidae; g__Lepus; s__Lepus_timidus |
| Phoxinus_phoxinus | 4 | 14 | 4 | d__Eukaryota; p__Chordata; c__Actinopteri; o__Cypriniformes; f__Leuciscidae; g__Phoxinus; s__Phoxinus_phoxinus |
| Martes_martes | 1 | 11 | 11 | d__Eukaryota; p__Chordata; c__Mammalia; o__Carnivora; f__Mustelidae; g__Martes; s__Martes_martes |
| Salmo_salar | 1 | 9 | 9 | d__Eukaryota; p__Chordata; c__Actinopteri; o__Salmoniformes; f__Salmonidae; g__Salmo; s__Salmo_salar |
| Abramis_brama | 1 | 3 | 3 | d__Eukaryota; p__Chordata; c__Actinopteri; o__Cypriniformes; f__Leuciscidae; g__Abramis; s__Abramis_brama |
| Rutilus_rutilus | 1 | 3 | 3 | d__Eukaryota; p__Chordata; c__Actinopteri; o__Cypriniformes; f__Leuciscidae; g__Rutilus; s__Rutilus_rutilus |
| Capra_hircus | 1 | 3 | 3 | d__Eukaryota; p__Chordata; c__Mammalia; o__Artiodactyla; f__Bovidae; g__Capra; s__Capra_hircus |

**Table S4. 2.** Ethogram of Eurasian beaver (*Castor fiber*) and otter (*Lutra lutra*) behaviours used to score camera-trap footage, including behaviour categories, specific behaviours, abbreviated codes, published definitions, and additional decision rules applied in this study. Ethogram was primarily created for beaver behaviour annotation, with additional otter-specific behaviours added, shaded grey in the table.

| Behaviour  category | Behaviour (specific) | Code | Campbell-Palmer Description | Additional descriptions and notes | References |
| --- | --- | --- | --- | --- | --- |
| Locomotion | Swim | SW | Most swimming occurs on water surface (head visible). Swimming underwater mainly when disturbed, entering lodge or foraging on aquatic plants |  | Campbell-Palmer, R. et al. (2015) |
|  | Walk | WA | On all fours, very short distances bipedally when carrying objects in forelegs | Note WA is only used when beaver is NOT carrying objects. If carrying objects, see LC or SC | Campbell-Palmer, R. et al. (2015) |
|  | Dive | DV | Often silent: base of back and tail may be seen at water's surface before disappearing underwater | Back and tail raised above water surface before diving head first. May be in relation to passing under an obstruction in the water. Note that sometimes diving is associated with tail slapping, and can indicate danger. If tail slapping occurs, record this aswell. If diving is sudden and rapid, as though in response to a threat, record this in the accompanying notes. | Campbell-Palmer, R. et al. (2015); Wilsson, 1971 |
|  | Run | RU |  | Quadrupedal movement on land that is distinctly faster than walk. Includes symmetric and assymmetric gaits | This study |
|  | Entering Water | EW |  | Enters water from land | This study |
|  | Exiting Water | EX |  | Exits water onto land. | This study |
| Foraging and feeding | Forage | FO | Gathering of vegetation on land, water's edge or underwater; will often carry material in mouth to take to a preferred location to feed on | Note this refers to the reaching for and/or collection of forage material, and is distinct from the eating of it. If eating is observed, use EA. For purposes of investigating optimal foraging theory, this behaviour was separated into Large Carry (LC) and Small Carry (SC) when foraging includes **transporting** of the foraged item. Only use FO if the behaviour is clearly foraging but the distinction between LC and SC cannot be made. Please note additionally whether the behaviour is aquatic or on land | Campbell-Palmer, R. et al. (2015) |
|  | Eat | EA | Often quite noisy chewing; will hold food item in forepaws | Clear eating, inlcuding chewing, observed, as opposed to gathering/movement of food or building material (distinct from foraging and bark stripping). If possible, note what the item being eaten is. | Campbell-Palmer, R. et al. (2015) |
|  | Small carry | SC | N/A | Foraging sub-behaviour in which beaver **transports** a small object by carrying it in the mouth. Object is small enough to be lifted rather than dragged (carrying items that are large enough to be dragged should be listed as "Large object carrying"). Objects can include twigs and small branches, grass, mud, leaves and small vegetation. If possible please note what the object is. Please note additionally whether the behaviour is aquatic or on land | This study |
|  | Large carry | LC | N/A | Foraging sub-behaviour in which the beaver **transports** a large object in the mouth and moves it by dragging rather than carrying in the mouth. Objects include branches and felled trees that are too large to be carried without dragging. If possible please note what the object is. Please note additionally whether the behaviour is aquatic or on land | This study |
|  | Forage: aquatic | FA | Often seen as a series of short dives in a small area, will carry vegetation to surface to take into shore area to feed or can remain in the water holding food in forepaws and feed with head and mouth just above the waterline | Recommend not to use this description but to use FO, LC or SC instead, with additional distinction between aquatic/land | Campbell-Palmer, R. et al. (2015) |
|  | Food Cache | FC | Tends to involve the cutting and carrying of non-peeled woody material for storage in water outside lodge | Recommend not to use this description but to use FO, LC or SC instead, with additional distinction between aquatic/land | Campbell-Palmer, R. et al. (2015) |
|  | Bark stripping | BS | Removal of bark from branches/sticks/tree trunks | Not to be confused with felling, in which individual is on hind legs, with head at angle and front paws on tree trunk | Campbell-Palmer, R. et al. (2015) |
|  | Exploration | EP |  | Sniffing, scanning and/or touching of objects, with or without movement. Note that this replaces SN: Sniffing, previously defined as sniffing objects such as the ground or feeding material, often results in other behaviours such as object carring or feeding | Mott et al., (2013) |
| Defensive/aggressive behaviours | Scent Mark | SM | Scent tends to be deposited on specifically made mounds of sediment/vegetation, often at territory borders | "Beavers are territorial and scent mark within their territory hereby signalling to beavers unknown to the family group that the territory is occupied" Wilsson, 1971. "Animal scrapes dirt and/or plant material into a mound then places cloaca above mound for a few seconds while depositing secretion on top of mound. Stamping of hind legs on mound could follow this behaviour" Bau, 2001. Note this is unlikely given all members of the study are from the same family group. Please flag a suspected scent marking behaviour | Campbell-Palmer, R. et al. (2015) |
|  | Fight | FI | Tends to occur with unrelated beavers, often involving biting around the rump and tail region | "An individual will lunge at or bite another beaver and fighting may be initialised. If the animals are in the water they will often swim in circles trying to reach each others hind. If on land, an attack will often lead to the animals standing on the hind feet and try to get a grip at the other individuals coat with the front feet and push it backwards" Bau, 2001. "This might occur when kits beg for food while an adult is feeding. Often a bite at a kit will be sufficient for the kit to withdraw" Brady and Svendson 1981 in Bau 2001. Note this disctinction from CP definition. If possible, note who the interaction was between and who aggression was from and directed towards. Also note this is distinct from play wrestling (PL) | Campbell-Palmer, R. et al. (2015), Bau 2001, Brady & Svendson 2001. |
|  | Tail slap | TS | Whilst in water, tail is raised out of water and brougt down fast onto water surface to make a loud and distinctive noise | Diving sometimes follows tail slapping (Bau 2001). Can be in response to a moving object but also can occur if animal has increased vigilance in response to a smell or sound as it functions as a warning for other members of the family group (Wilsson, 1971) | Campbell-Palmer, R. et al. (2015), Bau 2001, Wilsson 1971. |
|  | Alert | AT | N/A | Equivalent to "Vigilance" behaviour defined by Bau, 2001. Beaver stops performing a behaviour and lifts its head in clear response to a stimulus. May sit up on back legs and sniff the air in an alert posture. Note that pausing an activity to sniff and explore without clear vigilance behaviour does not constitute "Alert". This has been incorrectly scored previously and therefore please flag any ambiguous cases. | This study, Bau 2001 |
|  | Patrol | PA | Monitoring territory borders, sniffing and scent marking commonly included |  | Campbell-Palmer, R. et al. (2015) |
| Social and Grooming | Play | PL | Tends to be seen in younger animals, but not exclusive: can involve short bouts of wrestling like behaviours, climbing on top of each other, stealing items from each other etc. | Climbing on each other without aggression or tumbling (Mott et al., 2013). Note that Bau 2001 combines play and wrestling as "play-wrestling", defined as "two animals interacted by shoving and pushing each other using the front legs while standing upright on hind legs". Here we combine CP's definitions of Play and Wrestle, so please record any Wrestle behaviour as Play. Please note who the interaction is between (e.g. kit-kit) | Campbell-Palmer, R. et al. (2015), Bau, 2001, Mott et al., 2013 |
|  | Wrestle |  | Scent tends to be deposited on specifically made mounds of sediment/vegetation, often at territory borders | Please record any observations of Wrestle as PL | Campbell-Palmer, R. et al. (2015) |
|  | Self groom | SG |  | When grooming, beavers usually sit on their hind legs and groom the belly and the left and right side of their back alternatively. Includes grooming with forepaws, combing with double claw and hindpaw, grooming with teeth and/or body shaking. (Note body shaking is included in this category for 2023) | Graf et al., (2015); Mott et al., (2013), This study |
|  | Allogroom | AL | Grooming of family member with teeth; forepaws may be rested on the other animnal for contact and balance. Reinforces family bonds | Mutual grooming: two individuals groom each other simultaneously using teeth and/or front feet (Bau 2001). "This behaviour seems very important as an exppression of social contact or for maintaining the condition of the fur in places the animal cannot reach itself" Wilsson 1971. Please note who the interaction is between (e.g. kit-kit) | Campbell-Palmer, R. et al. (2015), Bau 2001, Wilsson 1971. |
|  | Kit carry | KC |  | Adult carrys kit in their mouth | This study |
|  | Nose touch | NT |  | Recognition behaviours or “greeting” between two individuals involving nose contact. Includes both nose to nose touching and nose to body (often neck) touching. This may be a social greeting and kits will perform nose touching when begging for food (Brady & Svendson 1981 in Bau 2001). Please note who the interaction is between (e.g. kit-kit) | Bau 2001, Brady & Svendson 1981 |
|  | Vocalisation | VO | Younger animals tend to be most vocal; older animals may vocalise when they meet when out and about. Threatened beavers may hiss and grind teeth |  | Campbell-Palmer, R. et al. (2015) |
|  | Dancing | DA |  | "The animal makes a series of body movements beginning with the head and spreading to the rest of the body as if shaking itself. The movement is exaggerated so that the head is moved in circles" (Bau 2001). Bau observed that this occurred when two animals were within 5 m of one another. "The behaviour often initialises mutual grooming between two un-mated individuals and the behaviour seems to express dominance over another member of the family group" (Wilsson, 1971). For this reason, the behaviour is classified under social interactions rather than locomotion. Note we have not previously observed this and this is new for 2023. | Bau 2001, Wilsson 1971 |
|  | Other social | SI |  | Other social interaction not covered under play, allogroom, kit carry, nose touching or dancing. Please describe the behaviour and note who the interaction is between and directed at. | This study |
| Habitat modification | Build | BU | Intricate movement and construction of felled material.sediment/vegetation into specific structures such as dams and lodges | Includes placing branch, mud, leaves or grass etc on dam or other structure. Note distinct from foraging behaviours which are focussed on collection rather than placement of material | Campbell-Palmer, R. et al. (2015) |
|  | Dig | DI | Construction of burrows/canals with forepaws | Includes digging and scratching in mud with forepaws and sliding mud forward to create a channel, similar to a bulldozer. | Campbell-Palmer, R. et al. (2015), This study |
|  | Felling | FE | Gnawing of trees, tending to hold head at an angle, raised on back legs with forepaws resting on trunk | Note this is quite distinct from bark stripping | Campbell-Palmer, R. et al. (2015) |
|  | Channel Deepening | CD | Digging and gnawing at material on bottom of beaver canal/forage trail and the piling of loose debris on either side of the resulting channel | This can be diffiult to distinguish from just "digging". Use this definition when gnawing and/or piling of loose debris are seen as well as digging. If digging and gnawing or piling are seen, do not record digging in addtion. | Campbell-Palmer, R. et al. (2015) |
| Rest | Sleep | SL |  | Sitting or laying with no visible activity or stretching. Sleeping consists of a series of different postures, e.g. lying on belly, sides or back. Unlikely to see this as happens in lodge. | Graf et al, 2015; Mott et al., 20211; Bau et al. 2001 |
|  | Rest | RE |  | Beaver observed sitting or standing still in relaxed posture for prolonged period but not asleep. This does not include a brief pause in activity. | This study |
| Other | Unknown | UK |  | Unable to determine the activity either due to fogging or blocking of camera, or obscured view | This study |
|  | Camera-related | CA |  | A behaviour in response to the presence of the camera, e.g. sniffing or exploring the camera | This study, Mott et al., (2013) |
|  | Other species | OS |  | Other species recorded. Please note what species in notes | This study |
|  | No animal present | NO |  | No animal present in video. Camera might have been triggered by wind or vegetation | This study |
|  | No behaviour | NB |  | No notable behaviour observed | This study |
| Otter-specific behavioural additions | Feeding- aquatic | HA |  | Active prey capture and handling in water, typically involving diving, swimming, or surface foraging in shallow ponds. Includes searching, chasing, and consuming prey while partially or fully submerged. | Kruuk, H. (2006) |
|  | Feeding- bank | HB |  | Prey handling or consumption at the water’s edge or on land, including feeding while stationary on the bank or with the head and forequarters in burrows, vegetation, or bank structures. Represents feeding behaviour with a more terrestrial component. | Kruuk, H. (2006) |
|  | Spraiting | SP |  | Deposition of faeces (spraints), typically at prominent locations such as logs, or banks, often accompanied by sniffing or pawing. Interpreted as territorial marking and communication behaviour. | Kruuk, H. (2006) |
|  | Play | PL |  | Social, non-aggressive interactions between two or more otters that are not directly associated with feeding or territorial behaviour. Includes chasing, wrestling, rolling, mock fighting, occurring in water or on land. | Kruuk, H. (2006),  Azevedo, et al. (2015) |

**Ethogram References:**

Azevedo, O., Correia, A., Magalhaes, A. & de Sousa, L. (2015) How do Common Otters (Lutra lutra, Linnaeus 1758) Interact? Behavioral Study on a Pair of Otters in Captivity. *Animal Behavior and Cognition*, 2(2), p. 124–131.

Bau, L. M., 2001, Behavioural ecology of reintroduced beavers (Castor fiber) in Klosterheden State Forest, Denmark., Masters thesis

Brady, C. A., and G. E. Svendsen. 1981. Social behavior in a family of beaver, Castor canadensis. Biology of Behaviour 6:99–114.

Campbell-Palmer, R., Gow, D., Campbell, R., Dickinson, H., Girling, S., Gurnell, J., Halley, D., Jones, S., Lisle, S., Parker, H., Rosell, F. and Schwab, G. (2015). The Eurasian Beaver Handbook: Ecology and Management of Castor fiber. Exeter: Pelagic Publishing.

Graf, P.M., Mayer, M., Zedrosser, A., Hackländer, K. and Rosell, F. (2016). Territory size and age explain movement patterns in the Eurasian beaver. Mammalian Biology, 81, pp. 587-594.

Kruuk, H. (2006). Otters: Ecology, Behaviour and Conservation. Oxford: Oxford University Press.

Mott, C.L., Bloomquist, C.K. & Nielsen, C.K. (2013) Within-lodge interactions between two ecosystem engineers, beavers (Castor canadensis) and muskrats (Ondatra zibethicus). *Behaviour*, 150(11), p. 1325–1344.

Wilsson, L., 1971. Observations and experiments on the ethology of the European beaver (Castor fiber L.). Viltrevy 8, 115–266

**Table S3.** Comparison of candidate spatio-temporal weighting thresholds used to derive camera-trap-based activity predictors for eDNA detection of *Castor fiber* and *Lutra lutra*. Camera detections were weighted using alternative spatial decay distances (200-3000 m) and temporal decay windows (7, 14 and 21 days) prior to each eDNA sampling event. Candidate models, with eDNA detection (presence/absence) as the response, were compared using expected log predictive density (ELPD) from leave-one-out cross-validation (LOO), with higher values indicating better predictive performance; SE denotes the standard error of ELPD. Predictive R² provides a complementary measure of model fit. The 200 m / 7-day decay combination (shaded) performed best and was retained for subsequent calculations of weighted activity.

| Species | Spatial Decay Distance (m) | Temporal Decay (days) | ELPD (LOO) | SE (ELPD) | R² |
| --- | --- | --- | --- | --- | --- |
| Castor_fiber | 200 | 7 | -163.52 | 7.56 | 0.209 |
| Castor_fiber | 500 | 7 | -165.02 | 7.43 | 0.200 |
| Castor_fiber | 1000 | 7 | -166.14 | 7.28 | 0.192 |
| Castor_fiber | 2000 | 7 | -166.35 | 7.24 | 0.190 |
| Castor_fiber | 3000 | 7 | -166.74 | 7.27 | 0.190 |
| Castor_fiber | 200 | 14 | -166.06 | 7.28 | 0.193 |
| Castor_fiber | 500 | 14 | -167.88 | 7.13 | 0.185 |
| Castor_fiber | 1000 | 14 | -167.98 | 7.00 | 0.179 |
| Castor_fiber | 2000 | 14 | -168.86 | 7.01 | 0.178 |
| Castor_fiber | 3000 | 14 | -168.89 | 6.95 | 0.175 |
| Castor_fiber | 200 | 21 | -167.54 | 7.20 | 0.186 |
| Castor_fiber | 500 | 21 | -168.67 | 7.01 | 0.178 |
| Castor_fiber | 1000 | 21 | -169.55 | 6.87 | 0.172 |
| Castor_fiber | 2000 | 21 | -169.59 | 6.87 | 0.171 |
| Castor_fiber | 3000 | 21 | -169.94 | 6.79 | 0.169 |
| Lutra_lutra | 200 | 7 | -163.23 | 7.48 | 0.211 |
| Lutra_lutra | 500 | 7 | -165.10 | 7.28 | 0.200 |
| Lutra_lutra | 1000 | 7 | -165.86 | 7.14 | 0.193 |
| Lutra_lutra | 2000 | 7 | -166.23 | 7.07 | 0.189 |
| Lutra_lutra | 3000 | 7 | -166.59 | 7.09 | 0.190 |
| Lutra_lutra | 200 | 14 | -165.63 | 7.17 | 0.193 |
| Lutra_lutra | 500 | 14 | -167.75 | 6.96 | 0.183 |
| Lutra_lutra | 1000 | 14 | -167.93 | 6.89 | 0.180 |
| Lutra_lutra | 2000 | 14 | -168.74 | 6.82 | 0.177 |
| Lutra_lutra | 3000 | 14 | -168.76 | 6.86 | 0.177 |
| Lutra_lutra | 200 | 21 | -167.43 | 7.07 | 0.187 |
| Lutra_lutra | 500 | 21 | -168.44 | 6.83 | 0.178 |
| Lutra_lutra | 1000 | 21 | -169.25 | 6.72 | 0.172 |
| Lutra_lutra | 2000 | 21 | -169.42 | 6.67 | 0.169 |
| Lutra_lutra | 3000 | 21 | -169.71 | 6.66 | 0.170 |

**Table S4.** Mean and standard deviation (SD) of read counts for taxa detected in negative controls, with species-specific limits of detection (LOD) calculated as mean + 3 SD and used to filter eDNA detections prior to community and richness analyses. Shaded taxa were domestic species removed from community analysis.

| Species | Mean Blank Reads | SD Blank Reads | LOD |
| --- | --- | --- | --- |
| Castor_fiber | 0.09 | 0.60 | 1.90 |
| Rana_temporaria | 5.09 | 33.77 | 106.40 |
| Bufo_bufo | 4.75 | 30.15 | 95.20 |
| Cobitis_taenia | 5.11 | 17.30 | 57.01 |
| Cottus_gobio | 13.61 | 63.25 | 203.35 |
| Gasterosteus_aculeatus | 2.52 | 13.13 | 41.91 |
| Phoxinus_phoxinus | 0.14 | 0.63 | 2.03 |
| Pimephales_promelas | 4.68 | 15.24 | 50.41 |
| Pungitius_pungitius | 8.82 | 58.49 | 184.30 |
| Salmo_trutta | 12.45 | 80.77 | 254.77 |
| Tinca_tinca | 3.05 | 20.20 | 63.65 |
| Phasianus_colchicus | 6.14 | 27.14 | 87.56 |
| Anatidae | 0.09 | 0.60 | 1.90 |
| Podiceps_cristatus | 0.09 | 0.60 | 1.90 |
| Sus_scrofa | 778.70 | 5111.43 | 16113.00 |
| Bos_taurus | 5.34 | 35.43 | 111.62 |
| Canis_lupus | 1.00 | 6.63 | 20.90 |
| Bos_taurus | 5.34 | 35.43 | 111.62 |
